# Exploiting apoptotic vulnerabilities in lung cancer cells during KIF11 inhibition

**DOI:** 10.64898/2026.11.30.770196

**Authors:** Amar Balihodzic, Katarina Cisarova, Petra Franzmayr, Dario Rizzotto, Michele Spanu, Allan Shuai Huang, Julia Kargl, Andreas Villunger, Marco J. Herold, Andreas Strasser, Philipp J. Jost, Michael A. Dengler

## Abstract

Therapy resistance in non-small cell lung cancer (NSCLC) remains a major clinical challenge, highlighting the need for new therapeutic strategies. Here, we explored the mitosis-specific kinesin KIF11 as a therapeutic target in NSCLC. Our multi-omics analysis revealed that KIF11 is highly expressed in lung adenocarcinoma, the most common subtype of NSCLC, and that such elevated expression is associated with shorter patient survival. KIF11 inhibitor treatment induced robust mitotic arrest across genetically diverse NSCLC cells, but cell death induction was often limited, including in patient-derived samples. In addition, a proportion of surviving cancer cells underwent mitotic slippage and formed polyploid subclones, independently of their *TP53* status. These cancer cells exhibited altered transcriptional programs, more aggressive features and reduced sensitivity to chemotherapy, highlighting potential drawbacks of KIF11 inhibitor monotherapy. We found that high basal expression of pro-survival BCL-XL promotes cancer cell survival and mitotic slippage after KIF11 inhibitor treatment. Surviving cells also exhibited increased pro-survival MCL-1 expression. Combination of a KIF11 inhibitor with a BCL-XL-targeting PROTAC DT2216 or a BCL-XL-specific BH3 mimetic A-1331852 induced efficient cell death in all NSCLC models tested. Co-targeting MCL-1 also enhanced killing of cancer cells together with the KIF11 inhibitor, although this effect was weaker and more variable between cell lines and patient samples. Cell fate tracking revealed that KIF11 inhibition creates stage-specific apoptotic vulnerabilities in NSCLC cells. BCL-XL blockade efficiently eliminates NSCLC cells in mitotic arrest, while targeting MCL-1 kills NSCLC cells while undergoing or emerging from mitotic slippage.

These findings show that KIF11 targeting has therapeutic potential in NSCLC, but incomplete cancer cell killing by monotherapy may promote the formation of aggressive, therapy-resistant subclones via mitotic slippage. We identified co-targeting of BCL-XL, or to a lesser extent MCL-1, as a rational combination strategy that can effectively eliminate NSCLC cells following KIF11 inhibition.

## Introduction

Lung cancer, with the most common form non-small cell lung cancer (NSCLC), remains the leading cause of cancer-related deaths worldwide (1). The main subtype of NSCLC is lung adenocarcinoma (LUAD) which is marked by genomic heterogeneity and often driven by activating alterations in protooncogenes, such as *EGFR* (15-50% of cases) and *KRAS* (25-30%). Also, loss-of-function alterations of tumor suppressor *TP53* are detected in nearly 50% of patients (2, 3). Targeted therapy and immunotherapy have improved the management of selected NSCLC patient groups (4). However, up to 65% of NSCLC patients lack targetable mutations (5). In addition, acquired resistance to targeted treatments and immunotherapies frequently leads to treatment failure, and management of progressed disease still heavily relies on chemotherapy (4, 6). However, chemotherapy often provides only modest survival benefits in these settings and causes high toxicity with treatment limiting side effects (7). This highlights the unmet need for the identification of novel drug targets and the development of improved treatment strategies against therapy-resistant NSCLC.

Targeting mitosis has been a cornerstone of cancer therapy for decades, largely utilizing non-specific microtubule-targeting agents such as taxanes, which commonly cause treatment-limiting adverse effects, including peripheral neuropathy (8). The current challenge is to identify mitotic regulators that can be targeted more selectively in novel anti-mitotic therapies with improved efficacy and lower toxicity.

Kinesin family member 11 (KIF11) belongs to kinesin motor protein family. It has a crucial role in the formation of the spindle apparatus that separates duplicated chromosomes during mitosis. KIF11 crosslinks antiparallel microtubules ensuring proper attachment of chromosomes to spindle microtubules. This allows kinetochore proteins to pull chromosomes to opposite poles, ensuring successful cytokinesis and cell division, with each daughter cells receiving the correct set of chromosomes (9). KIF11 overexpression has been detected in numerous tumor entities where it contributes to uncontrolled cell proliferation (10). Consequently, KIF11 inhibition has been explored as a therapeutic approach and has shown promising effects in several pre-clinical cancer models (11–13). Multiple KIF11 inhibitors have been developed, and several have entered clinical trials, especially for blood cancers (14–16).

Intrinsic (or mitochondrial) apoptosis, the regulated cell death process induced by nearly all intracellular stress signals including those evoked by most cancer therapeutics, is controlled by the balance between pro-survival and pro-apoptotic members of the BCL-2 protein family (17). Whereas some family members (e.g., BCL-2, BCL-XL and MCL-1) promote cell survival, two sub-groups instead drive apoptosis: the BH3-only proteins, (e.g., BIM and NOXA), which are critical for the initiation of apoptosis, and the essential effectors, BAX and BAK. Complex interactions within the BCL-2 protein family control the induction of apoptosis and cellular demolition (17). Apoptosis is frequently deregulated in cancer, for example by aberrant upregulation of pro-survival members of the BCL-2 family, securing cancer cell survival during stress conditions (18). The pro-survival genes *BCL2L1* (encodes BCL-XL) and *MCL1* are among the most frequently amplified genes in solid tumors, including NSCLC (19–21). Of note, abnormally increased expression of BCL-XL is frequently associated with disease progression and treatment resistance (22–24). Furthermore, BCL-XL and MCL-1 play critical roles in determining cell fate following anti-mitotic treatment by regulating whether cells survive prolonged mitotic arrest or undergo apoptosis (25–28).

Proteins of the BCL-2 family have become prime targets for cancer therapy. Drugs called ‘BH3 mimetics’, which mimic the activity of pro-apoptotic BH3-only proteins to neutralize selected pro-survival BCL-2 proteins, and Proteolysis Targeting Chimera (PROTAC) agents, which utilize the endogenous protein degradation machinery, have been developed and entered the clinic to promote apoptosis in malignant cells (29, 30).

To investigate the therapeutic potential of KIF11 in lung cancer, we combined analyses of human multi-omics datasets with functional studies in different NSCLC models, including patient-derived samples. We show that KIF11 is highly expressed in NSCLC and that its inhibition induces robust mitotic arrest. However, KIF11 inhibitor monotherapy often induces only limited killing of cancer cells, permitting them to undergo mitotic slippage and form aggressive polyploid malignant subclones. Co-targeting KIF11 and BCL-XL, or to a lesser extent MCL-1, increases the killing of malignant cells and prevents the emergence of polyploid derivatives, supporting a promising combination strategy for NSCLC.

## Materials and Methods

### Bioinformatic analysis

All the analyses were performed using in-house scripts in R v4.4.1. TCGA LUAD RSEM-derived gene expression values were transformed as log₂(RSEM + 0.001). Only somatic variants labelled “PASS” were retained. TRACERx sequencing data were processed using nf-core/rnaseq v3.18.0 with Nextflow v24.10.4, STAR v2.7.11b and Salmon v1.10.3 against GRCh38. Gene-level TPM values were used, averaging multiple regions within each patient and tissue type for tumor-normal and survival analyses. CPTAC LUAD KIF11 protein measurements were retained on their supplied scale and two missing measurements were excluded.

*KIF11* expression was compared between tumor and normal tissues using two-sided Mann-Whitney rank sum test for unpaired and Wilcoxon signed-rank tests for paired comparisons. In TRACERx multiple observations within a patient and tissue type were averaged. TCGA LUAD tumors were additionally compared between early stages (I–II) and late stages (III–IV) using a two-sided Mann-Whitney rank sum test. Samples without a valid stage information were excluded.

For TCGA LUAD driver analyses, tumors were classified as altered when either a “PASS” somatic mutation or a nonzero GISTIC call was recorded for the respective gene. Copy-number events included shallow and deep deletions, gains and amplifications. *KIF11* expression was compared between altered tumors and non-altered tumors using two-sided Mann-Whitney rank sum tests, with Benjamini–Hochberg correction across all tested drivers. Associations between *KIF11* and *MKI67* expression were assessed in TCGA tumor samples using Pearson and Spearman correlations.

Overall survival was analyzed with Kaplan–Meier estimates using log-rank tests. Patients without a valid event status or missing follow-up time were excluded from the analysis. Follow-up was administratively censored at 60 months. Patients were classified into “high” and “low” *KIF11* expressing tumors using the median of normalized RNA-seq RSEM values. In addition, we analysed the “high” and “low” expression groups in combination with *TP53* somatic mutation status. We computed global and pairwise log-rank tests for the resulting four groups, and we applied Benjamini-Hochberg correction across the six pairwise comparisons.

LuCa single-cell analyses included 704,834 cells from 315 LUAD-labelled specimens belonging to 172 patients. We merged existing cell annotations into nine broader cell classes and we retained original UMAP coordinates. *KIF11* expression was displayed as log1p. Ridgelines showed expression distributions among cells with nonzero expression and were scaled to equal peak heights.

DepMap cell lines were refactored as “NSCLC” cell lines and “other cancers” based on the lineage/subtype metadata, and the median log viability after filanesib treatment at the maximal dose (0.156 µM) was extracted from the relative column. Non-cancerous cell lines were removed from the analysis, as were those without viability data. A one-sided Brunner-Munzel test was performed against the alternative hypothesis that viability is lower in NSCLC than in other cancer entities. This test was chosen because it assumes neither equal variances nor identical distribution shapes and can handle unbalanced group sizes. Analyses were performed using a custom script in R following the tidyverse paradigm (https://doi.org/10.21105/joss.01686).

### Cell culture and drug treatments

Human cancer cell lines of different NSCLC subtypes were used: A549, H23, H460, HCC827, H596, H1299, H441, H358. All of these cancer cell lines were purchased from American Type Culture Collection (ATCC) and were authenticated with in-house STR profiling analysis. Cells were propagated in RPMI 1640 medium (Gibco, cat #31870025) supplemented with 10% (v/v) heat-inactivated fetal bovine serum (FBS; Serana, cat #S-FBS-SA-025), 1% (v/v) L-glutamine (Gibco, cat #25030123) and 1% (v/v) Anti-Anti (Gibco, cat #15240062) and were kept at 37 °C and 5% CO_2_. Cells were monthly checked for mycoplasma contamination using the Venor GeM Classic kit (Minerva BioLabs, cat #11-1025).

*TP53* knock-out cancer cell line derivatives were established from their wild-type *TP53* parental cells using a ribonucleoprotein (RNP) strategy consisting of recombinant Cas9 (NLS-wtSpCas9, GenScript, cat #RC00001-0.1) and multiple sgRNAs (GenScript EasyEdit sgRNA) that target different loci within the *TP53* gene. The RNP complex was electroporated into cancer cells using SF Cell Line 4D-Nucleofector X Kit S (Lonza, cat #V4XC-2032). Knock-out of expanded modified cells was assessed by Tracking of Indels by Decomposition (TIDE) analysis to determine the spectrum of gene loss and by immunoblotting confirm the loss of TP53 protein expression. *TP53* sgRNAs sequences: #1: CGCUAUCUGAGCAGCGCUCA, #2: GUGCUGUGACUGCUUGUAGA and #3: CAACAAGAUGUUUUGCCAAC.

Cancer cells were treated with the following compounds: KIF11i (Filanesib, ARRY-520, MedChemExpress, cat #HY-15187), the broad-spectrum caspase inhibitor Q-VD-OPh (MedChemExpress, cat #HY-12305), BCL-XLi (A-1331852, MedChemExpress, cat #HY-19741), BCL-XL PROTAC (DT2216, MedChemExpress, cat #HY-130604), MCL-1i (S63845, MedChemExpress, cat #HY-100741), ZM447439 (Szabo Scandic, cat #CAY13601-5), puromycin (Sigma-Aldrich, cat #P8833). Cisplatin and etoposide were obtained from the Hospital Pharmacy, Pharmaceutical Oncology Department, Medical University of Graz. Combination treatments were administered simultaneously.

Synchronization of cells at the G1/S boundary was achieved by a double-thymidine block. Briefly, cells were treated for 20 h with thymidine blocking solution at a final concentration of 2 mM (MedChemExpress, cat #HY-N1150). The cells were then washed 2x with PBS and incubated with fresh culture medium for 9 h. The cells were then treated with the second thymidine blocking solution for 18 h, washed 2x with PBS and subsequently used for analysis. Synchronization of cells at G2 and M phase was done by using the mitotic shake-off method. Briefly, cells were treated with 0.1 µM KIF11i for 24 h. The mitotic fraction of cells was obtained by collecting the floating cells with gentle shaking and washing the dish with PBS to detach the mitotic cells. The remaining attached cells were harvested and used as G2 cell cycle phase cells. Isolated mitotic cells were either harvested immediately or released into KIF11i-containing medium for further analysis.

### Primary NSCLC cells

All primary NSCLC samples were collected and used under the approval of the local human ethics committee (EK Nr 34-102 ex 21/22). 3D cultures were generated using the protocol published by Li et al (31). Briefly, tumor tissue was washed, minced and digested and then incubated briefly with trypsin plus the ROCK inhibitor Y-27632 (10 mM; Abmole, cat #M1817) to promote dissociation. Cells were passed through a 70 µm stainless steel strainer and counted. Up to 200,000 cells were pelleted, resuspended in Cultrex Reduced Growth Factor basement membrane extract (BME), Type 2, Pathclear (R&D Systems, cat #3532-005-02) at ∼3 µL BME per 1,000 cells (e.g., 150,000 cells → 450 µL BME), and 50 µL droplets were plated into pre-warmed 24-well plates. Droplets were allowed to solidify and incubated at 37 °C and were then overlaid with 500 µL warm organoid medium. Medium was refreshed every 3 days.

Cultures were passaged as needed (typically when >30% of organoids exceeded ∼200 µm or began to fuse). Domes were washed, dissociated with trypsin + 10 µM Y-27632, neutralized, mechanically dissociated, centrifuged (300 × g, 5 min, 4 °C), counted and re-embedded in BME (∼100,000 cells per 300 µL) as 50 µL droplets.

For drug treatments, cells were resuspended in BME, domes plated into round-bottom 96-well plates (10 µL; ca. 20,000 cells/well) and overlaid with 200 µL organoid medium lacking Y-27632. After three days, medium was replaced with 200 µL medium (without Y-27632) containing filanesib or the indicated drug combinations. Following 72 h treatment, cell viability was assessed using the CellTiter-Glo® 3D Cell Viability Assay according to the manufacturer’s instructions. Five technical replicates were performed per condition.

### RNA sequencing

Total RNA was isolated with peqGOLD Total RNA Isolation Kit (VWR Life Science, USA) and transcriptome libraries were constructed for sequencing on the Illumina NovaSeq 6000 platform by Novogene GmbH, Germany, which also performed read filtering (removal of adapter-contaminated reads, reads containing >10% ambiguous bases, and low-quality reads with >50% bases having Phred quality ≤5). Clean reads were next processed using the nf-core/rnaseq pipeline (https://doi.org/10.5281/ZENODO.17909656), including quality assessment using fastqc (0.12.1), mapping of the reads to human reference genome version GRCh38 (hg38) using STAR (v2.7.9a), and gene expression was quantified using Salmon (v1.10.1) including additional quality control, adapter trimming, read alignment, and gene-level quantification using standardized workflows. Differential gene expression and Gene Set Enrichment Analysis (GSEA) analyses were performed using a custom R package (RNA-SAIL v2.0) developed by the authors, available on GitHub at (https://github.com/OncologyMedunigraz/rna-sail) with default settings, LFC threshold of ±1 and FDR of 0.05.

### Flow cytometry

For cell death analysis, cells were harvested, washed with PBS and resuspended in 1x Annexin V Buffer (0.1M HEPES, 1.5M NaCl, 0.25M CaCl_2_, pH 7.4) containing 1 µg/mL propidium iodide (Sigma-Aldrich, cat #P4864) and 2,5 µL/sample (ca 0,5x10^6^ cells) of APC Annexin V (BioLegend, cat #640941). For analysis of cell cycle distribution and DNA content, cells were harvested, washed in PBS, and fixed in cold 70% ethanol for at least 30 min at 4 °C. Cells were then washed 2x with PBS and resuspended in PBS with 100 µg/mL RNAse A (Thermo Scientific, cat #EN0531) and 50 µg/mL propidium iodide (Sigma-Aldrich, cat #P4864). The samples were analyzed using a CytoFLEX S Flow Cytometer (Beckman Coulter).

BCL-XL and MCL-1 proteins were measured by intracellular flow cytometry. Following treatment with KIF11i or vehicle (control), cells were harvested at designated time points, fixed and then permeabilized using the eBioscience™ Foxp3/Transcription Factor Staining Buffer Set (Thermo Fisher Scientific, cat #00-5523-00). Fixed cells were divided into two aliquots. One aliquot was stained with Alexa Fluor 647-conjugated anti-MCL-1 antibody (WEHI, clone #38/04-19C4-15) and PE-conjugated anti-BCL-XL antibody (Abcam, cat #ab208747). The second aliquot was stained with the corresponding Alexa Fluor 647-conjugated IgG isotype control (WEHI) and PE-conjugated IgG isotype control (Abcam, cat #ab209478) antibodies. Discrimination between live and dead cells was done using live/dead stain (LIVE/DEAD™ Fixable Aqua Dead Cell Stain Kit, cat #L34957). Samples were analyzed in a FACSSymphony A3 (BD Biosciences). Acquired data were analyzed with FlowJo software (v10.9.0).

### Generation of polyploid cell lines

A549, A549 *TP53* KO and H1299 cells were treated twice for 72 h with 0.5 µM KIF11 inhibitor (filanesib). The cells were stained with 1 µM SiR-DNA (Spirochrome, cat #SC007) for 1 h. >4N cell population was then sorted by using a FACSAria IIIu (BD Biosciences). Sorted cells were expanded over the course of 2-3 weeks and their ploidy status confirmed with PI staining, and karyotyping (Diagnostic and Research Institute of Human Genetics, Medical University of Graz).

### Generation of BCL-XL and MCL-1 overexpressing cancer cell lines

H460 and H23 human lung cancer cells overexpressing BCL-XL were generated by transducing their parental cells with 3541 pMIG Bcl-XL (Addgene #8790, originally a gift from Dr Stanley Korsmeyer, Dana Farber Institute, Boston, MA, USA) retroviral supernatant, followed by FACS sorting of GFP positive cells. H460 and H23 cells overexpressing MCL-1 were generated by transducing their parental cells with pLenti CMV MCL1 Puro (Addgene #140746, originally a gift from Dr Scott Dixon, Stanford University, Stanford, CA, USA) lentiviral supernatant, followed by selection in 2 µg/mL puromycin for one week.

### Trans-well migration and invasion assays

Cell migration and invasion were assessed using Corning BioCoat Control Inserts (#354578) and Matrigel Invasion (#354480) Chambers with 8.0 µm PET Membrane, according to the manufacturer’s instructions. Briefly, cells were starved overnight in serum-free medium (0.1% BSA). A total of 30,000 cells in serum-free medium was seeded into upper chambers, while the lower chamber contained medium supplemented with 10% FBS. The chambers were incubated at 37 °C for 24 and 30 h for migration and invasion assays, respectively. Cells on the upper side of the membrane were removed using cotton swabs. Cells on the lower side of the membrane were fixed with 100% methanol for 10 min and then stained with 0.1% crystal violet for 15-20 min. After the membranes were washed with PBS, the number of migrated and invaded cells was quantified from 5 random fields per insert using a Zeiss Axio Observer 5 inverted microscope and ImageJ/Fiji software analysis.

### Cell fate profiling using time-lapse microscopy

H358 (2500) and A549 (750) lung cancer cells/well were seeded into 96-well flat bottom plates. After overnight incubation, the cells were treated with the indicated drugs. The whole wells were imaged with Nikon ECLIPSE Ti2 microscope equipped with a humidified chamber. Cells were imaged every 10 min using the 10x objective. For the analysis, 50 cells were randomly selected, and cell fates were assessed manually according to cell morphology. After mitosis, one daughter cell was randomly selected and continued to be tracked. Data analysis was performed by using the NIS-Elements AR Analysis program (v5.20.02). Noted time frames were converted into cell fate duration, and graphs were produced in GraphPad Prism (v10.8.0).

### Immunoblotting

Cells were harvested by trypsinization. Samples were lysed in Pierce RIPA buffer (Thermo Scientific, cat #89900) with protease (Sigma-Aldrich, cat #P8340) and Pierce phosphatase (Thermo Scientific, cat #A32957) inhibitors. Protein concentration was measured by using the BCA Protein Assay Kit (Millipore, cat #71285-3). Lysates were diluted with 4x Laemmli Sample Buffer supplemented with 10% (v/v) 2-mercaptoethanol (Bio-Rad, cat #1610747) and denatured by boiling at 95 °C for 10 min. Proteins were separated according to molecular weight by SDS-PAGE using Mini-PROTEAN TGX Stain-Free Precast Gels (Bio-Rad, cat #4568084) and transferred onto nitrocellulose membranes (Bio-Rad, cat #1620094) by using a PowerPac Basic Power Supply (Bio-Rad). Membranes were blocked for 1 h at room temperature in 5% milk in Tris Buffered Saline (TBS, Bio-Rad, cat #1706435) supplemented with 0.1% (v/v) Tween 20 (Sigma-Aldrich, cat #P2287). Membranes were then incubated overnight at 4 °C with primary antibodies diluted in blocking solution. The next day, membranes were washed and incubated at RT for 1 h in HRP-conjugated secondary antibodies diluted in blocking solution. After further washing, quantification of signals was done with Immobilon Forte Western HRP substrate (Millipore, cat #WBLUF0100) and ChemiDoc Imager (Bio-Rad). The following antibodies were used: Eg5 Rabbit mAb (Cell Signaling, cat #14404, clone E1L3W), BCL-XL Antibody (Santa-Cruz, cat #sc-8392, clone H-5), Phospho-BCL-XL-S62 Rabbit pAb (ABclonal, cat #AP0314), MCL-1 Rabbit mAb (Cell Signaling, cat #5453, clone D35A5), NOXA Mouse mAb (Sigma-Aldrich, cat #D54805, clone 114C307), Cyclin B1 Antibody (Santa-Cruz, cat #sc-245, clone GNS1), p21 Waf1/Cip1 (Cell Signaling, cat #2947, clone 12D1), Histone H3 Rabbit mAb (Cell Signaling, cat #4499, clone D1H2), PARP Antibody (Cell Signaling, cat #9542), β-actin Antibody (Santa-Cruz, cat #sc-47778, clone C4), HSP70 Antibody (Santa-Cruz, cat #sc-32239, clone 3A3), p53 (Santa-Cruz, cat #sc-126, clone DO-1), GAPDH (Santa-Cruz, cat #sc-32233, clone 6C5), MDM2 (Invitrogen, cat #MA1-113, clone IF2), ANKRD26 (GeneTex, cat #GTX128255), β-Tubulin (Santa-Cruz, cat #sc-53140, clone 3F3-G2), caspase-2 (Merk, cat #MAB3507, clone 11B4), α-Actinin (Santa-Cruz, cat #sc-17829, clone H-2), PIDD1 (Enzo Life Sciences, cat #ALX-804-837-C100, clone Anto-1), RAIDD (Proteintech, cat #10401-1-AP). Quantification of signal was done by densitometric analysis using ImageLab software (Bio-Rad, v6.0.1).

### Statistical analysis

The details of experiments, including statistical tests used, number of experiments, and dispersion and precision measures, are stated in the figure legends. All statistical tests were performed using GraphPad Prism (v10.8.0) or R (v4.4.1).

## Results

### *KIF11* is overexpressed in lung adenocarcinoma and this is associated with inferior patient survival

To explore the role of KIF11 in lung cancer, we first evaluated *KIF11* expression in human tumor samples compared to healthy lung tissue in different publicly available LUAD datasets (Figure 1A, S1A). Both, the Tracking Non–Small-Cell Lung Cancer Evolution through Therapy (TRACERx (32)) cohort (n=342; n=91 matched tumor-normal pairs) and The Cancer Genome Atlas (TCGA (33)) cohort (n=515; n=58 matched tumor-normal pairs) showed that *KIF11* RNA expression is significantly increased in the tumor compared to healthy tissue (Figure 1A, S1A). These findings were validated at the protein level using KIF11 expression data from the Clinical Proteomic Tumor Analysis Consortium (CPTAC) LUAD cohort (normal: n=102, tumor: n=108) (Figure 1B) (34). Furthermore, analysis of single cell (sc)RNA sequencing data (704,834 single cells from 315 samples from 172 LUAD donors) confirmed that the tumor cell compartment is a major source of *KIF11* expression (Figure 1C, D and S1B) (35).

**Figure 1:**
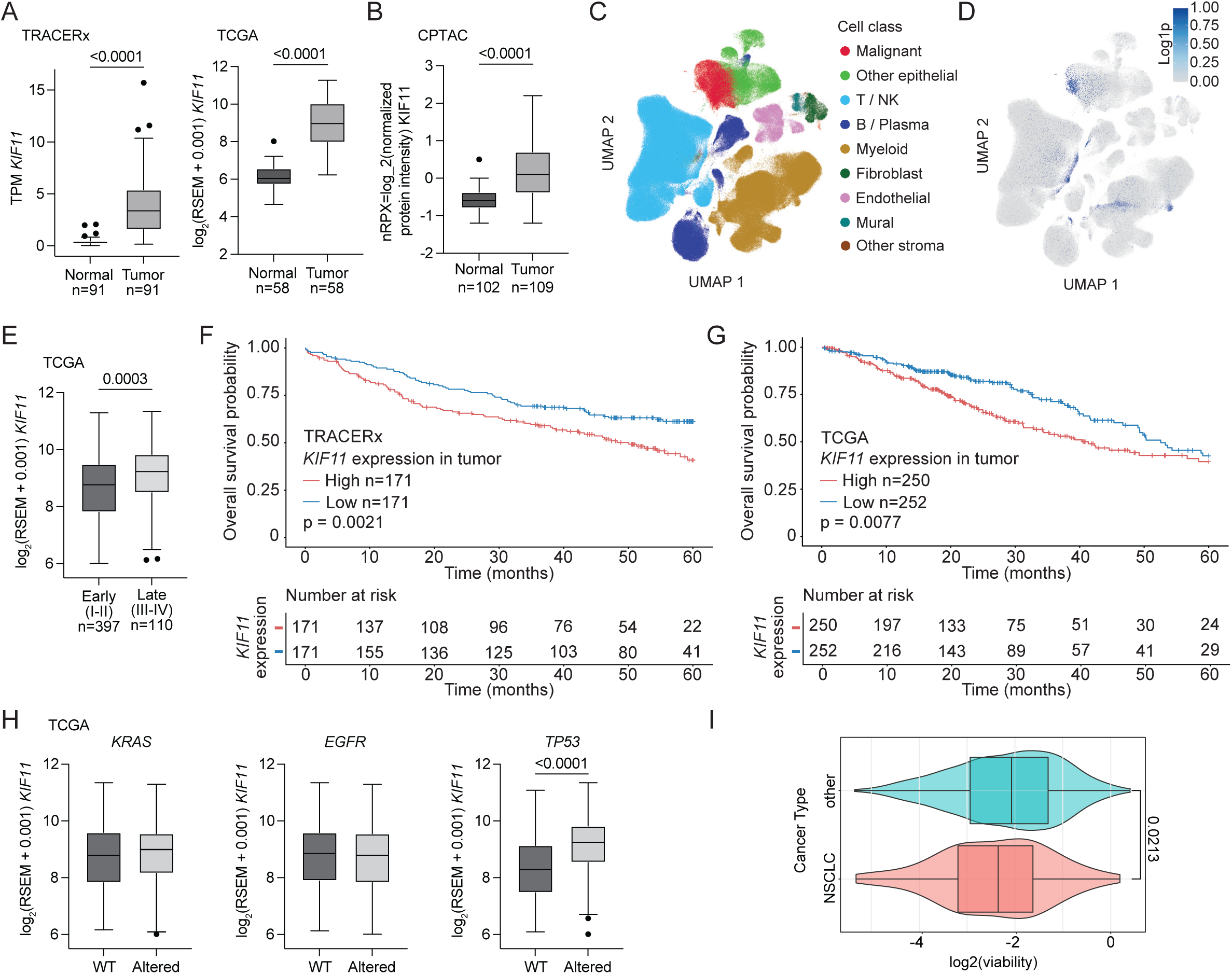
*KIF11* is upregulated in lung adenocarcinoma and associated with poor patient survival. **A**. *KIF11* mRNA levels in healthy lung tissue and matched LUAD tumor samples from the TRACERx (n=91; left panel) and TCGA (n=58; right panel) cohorts. **B**. KIF11 protein levels in normal lung tissue and LUAD tumors in the CPTAC cohort (normal: n=102, tumor: n=109). **C** and **D**. scRNA sequencing data of 704,834 single cells from 315 samples from 172 LUAD patients. UMAP highlighting cell type annotations (C). UMAP showing the cellular distribution of *KIF11* expression (D). **E**. *KIF11* mRNA levels in early (n=397) *versus* late-stage (n=110) tumor samples in the TCGA dataset. **F** and **G**. Kaplan-Meier curves comparing overall survival of TRACERx (F) and TCGA (G) cases with *KIF11*-high *versus KIF11*-low expression, stratified by the median *KIF11* expression. **H**. Comparison of *KIF11* mRNA expression across LUAD samples stratified by *KRAS*, *EGFR* and *TP53* mutation/alteration status. **I**. Violin plots comparing relative viability of NSCLC cell lines (n=91) *versus* other cancer cell lines (n=596) following filanesib treatment, based on PRISM drug-repurposing screens. Data in (A) were analyzed by the Wilcoxon signed-rank test (paired). Data in (B), (E) and (H) were analyzed by the Mann-Whitney rank sum test. Data in (F) and (G) were analyzed by the log-rank test, and data in (I) were analyzed by a one-sided Brunner-Munzel test (alternative = “less”). Significant p values are indicated in the graphs.

Next, we evaluated the association between *KIF11* expression and tumor stage. This revealed that samples from patients with late-stage tumors showed significantly higher *KIF11* expression than early-stage LUAD samples (p = 0.0003; Mann-Whitney rank sum test) (Figure 1E). Survival analysis revealed that *KIF11* expression is an independent prognostic factor in LUAD when stratifying patients according to their *KIF11* mRNA levels (median cutoff). In both, the TRACERx and the TCGA LUAD cohort, the patients with higher *KIF11* mRNA expression had significantly poorer overall survival (TRACERx: p = 0.0021, log-rank test; TCGA: p = 0.0077, log-rank test) (Figures 1F, G). This indicates a tumor-promoting function of KIF11 and its association with more aggressive disease. Indeed, *KIF11* mRNA levels showed a high correlation (Pearson r = 0.905, p < 0.001; Spearman ρ = 0.908, p < 0.001) with the levels of *MKI67* mRNA (encoding the proliferation marker Ki-67) (Figure S1C). We also examined whether elevated *KIF11* expression is linked to specific molecular subtypes. We did not observe any association with major oncogenic drivers, such as mutations in *KRAS* or *EGFR*, but *KIF11* expression was significantly higher in cancers with *TP53* mutations (P = <0.001, Mann-Whitney rank sum test) (Figure 1H). This is consistent with reports that *TP53*-mutated tumors exhibit higher proliferation compared to tumors with wild-type *TP53* (36). However, we did not observe inferior survival of patients with *KIF11-*high/*TP53*-mutated cancers when compared to patients with *KIF11-*high/*TP53*-WT cancers (Figure S1D). These data indicate that KIF11 plays a relevant role across different molecular subtypes of lung cancer.

Together, these findings indicate that KIF11 protein may represent a promising therapeutic target in LUAD. We tested this hypothesis by using the established KIF11 inhibitor filanesib (16). Data from PRISM drug-repurposing screens (37) revealed a significant tendency for human NSCLC cell lines to have reduced viability after filanesib treatment, when compared to cell lines derived from other cancer types (p = 0.0213, Figure 1I), indicating therapeutic vulnerability.

### KIF11 inhibition induces rapid and deep mitotic arrest in NSCLC cells with variable cell fate outcomes

To further investigate the therapeutic potential of KIF11 in lung cancer, we evaluated a panel of different NSCLC cell lines for their response to the KIF11 inhibitor filanesib (KIF11i). As expected for targeting a mitotic kinesin, cell cycle analysis and morphological assessment showed that all cell lines treated with KIF11i underwent significant mitotic arrest within 24 h, displaying the characteristic rounded-up morphology (Figure 2A and S2A). Analysis of an extended NSCLC cell line panel with a diverse genetic background (Figure S2B) revealed that induction of cell death was limited in most cell lines, even after 72 h of treatment with KIF11i (Figure 2B). A549, H441, and HCC827 cells were most resistant to KIF11-inhibtor induced cell death with ∼80% of the cell remaining viable at 72 h. H23 and H460 cells were considerably more sensitive, with only ∼42% and ∼29% viable cells detectable after 72 h of treatment with KIF11i, respectively. H596, H358 and H1299 cell lines showed intermediated sensitivity. Higher concentrations of KIF11i (1 μM vs 0.1 µM) did not substantially increase cell death. Notably, the extent of KIF11i-induced cell death was independent of *TP53* status (Figure S2B). For example, A549 *TP53* KO showed an almost identical response when compared to the parental wt *TP53* A549 cells (Figure 2A, B). As expected, induction of cell death in sensitive cells could be prevented by addition of the broad-spectrum caspase inhibitor Q-VD-OpH, confirming apoptosis as the mode of cell death (Figure S2C). We also evaluated the impact of the KIF11i in four primary samples from LUAD patients with diverse genetic background, including *TP53*-mutated samples, and different treatment status (Figure S2D). Similar to most of the lung cancer cell lines tested, treatment of the 3D LUAD cultures showed only modest reduction in viable cells after treatment with KIF11i (Figure 2C).

**Figure 2.**
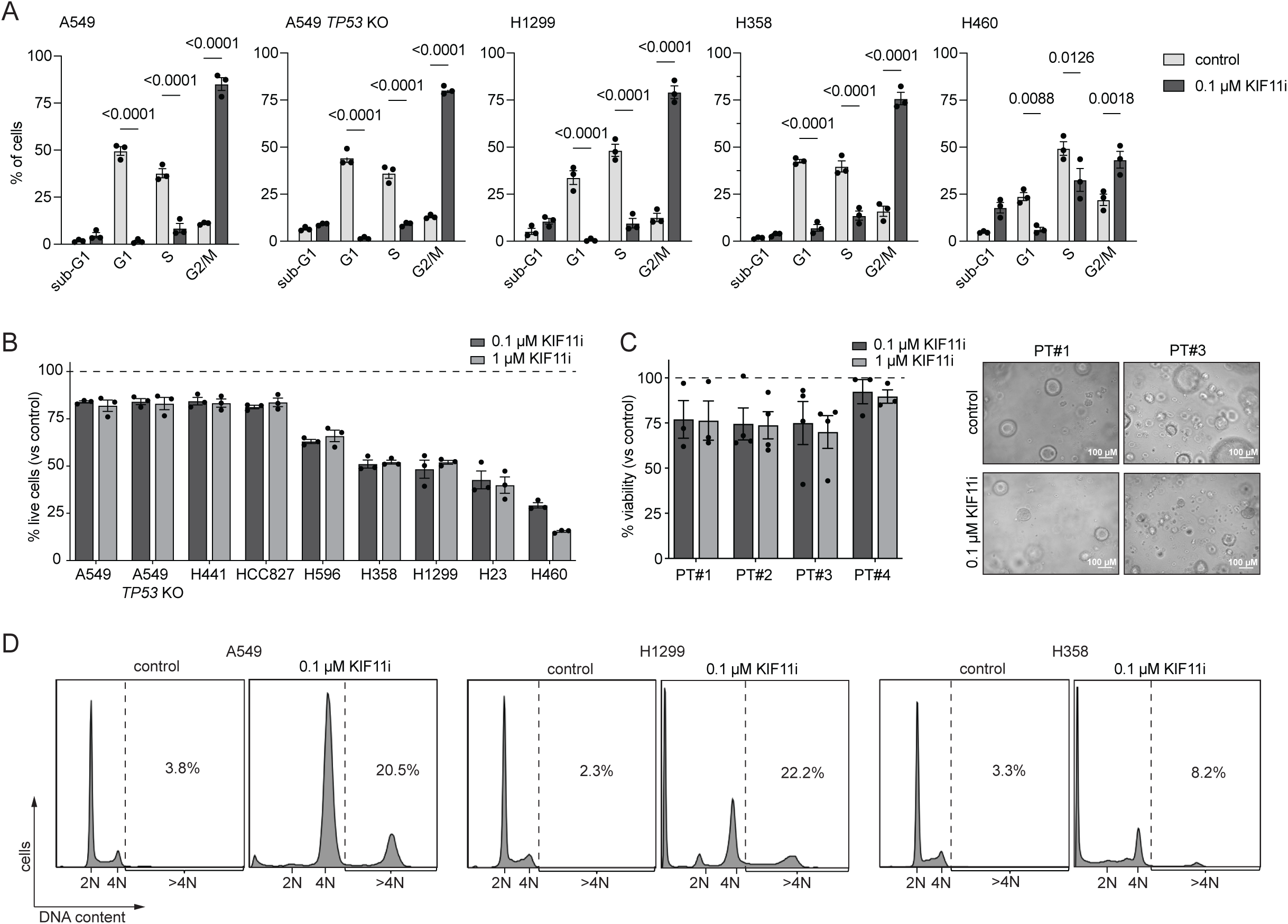
KIF11 inhibition induces mitotic arrest but variable killing of NSCLC cells. **A**. Cell cycle analysis of the indicated NSCLC cell lines treated with 0.1 µM KIF11i for 24 h. **B**. Analysis of cell viability of the indicated NSCLC cell lines after 72 h of treatment with 0.1 or 1 µM KIF11i. **C**. Cell viability analysis of LUAD organoids after 72 h of treatment with 0.1 or 1 µM KIF11i (left panel). Representative images of two primary LUAD samples after treatment with 0.1 µM KIF11i for 24 h (right panel). **D**. DNA content analysis in the indicated cell lines after 72 h of treatment with 0.1 µM KIF11i. Representative images of three independent experiments. Data in (A), (B) and (C) are presented as mean ± SEM of three independent experiments. Data in (A) were analyzed by two-way ANOVA corrected with Bonferoni’s correction method for multiple comparisons. p values are indicated on the graphs.

Next, we investigated the fate of cells entering mitotic arrest but not undergoing cell death upon extended KIF11i treatment in cancer cell lines with different sensitivity. Analysis of DNA content of KIF11i-treated cells demonstrated that surviving cancer cells remain in G2/M cell cycle arrest. Interestingly, we also observed an additional cell population with increased (>4N) DNA content (Figure 2D and S2E), indicating that a proportion of cells undergoes mitotic slippage that allows them to exit prolonged mitotic arrest and enter a new interphase without division (i.e. a pseudo-G1 interphase), thus doubling their genetic content (38). Interestingly, we did not only observe mitotic slippage and increased ploidy (>4N) in the most resistant NSCLC cell lines (e.g. A549: 20.5% >4N), but also in medium-sensitive cell lines (H1299: 22.2% >4N; H358: 8.2% >4N) (Figure 2D). Notably, polyploidization was observed in both *TP53* wild-type (A549) and *TP53-*deficient cancer cell lines (H1299, H358).

Together, these data show that pharmacological inhibition of KIF11 induces deep mitotic arrest and can kill a subset of NSCLC cells, but prolonged mitotic arrest and subsequent mitotic slippage might limit effective eradication of lung cancer cells using single agent KIF11i treatment.

### KIF11 inhibitor-induced mitotic slippage promotes the formation of aggressive clones with increased ploidy

To further characterize the cells with increased DNA content arising after slippage from KIF11i-induced mitotic arrest, we isolated the slipped >4N population from several lung cancer cell lines (A549, A549 *TP53* KO and H1299). Following proliferative recovery, DNA content analysis confirmed that the isolated cells have increased ploidy compared to their parental cell lines (Figure 3A). Slipped polyploid cells were also markedly larger with expanded cytoplasmic volume and a single enlarged nucleus (Figures S3A and S3B). Karyotyping of metaphase arrested chromosomes showed variable aneuploidy in individual cancer cell lines, but chromosome count was on average 1.6-2.0 times higher in the isolated >4N cells (Figure 3B). Parental cell lines averaged 54 chromosomes for A549 (74 for A549 *TP53* KO; 100 for H1299), while isolated >4N cells showed substantially higher chromosome counts (A549 >4N: 112; A549 *TP53* KO >4N: 120; H1299 >4N: 156). All >4N cell lines also exhibited increased numerical chromosome aberrations compared to the parental counterparts (Table S1).

**Figure 3.**
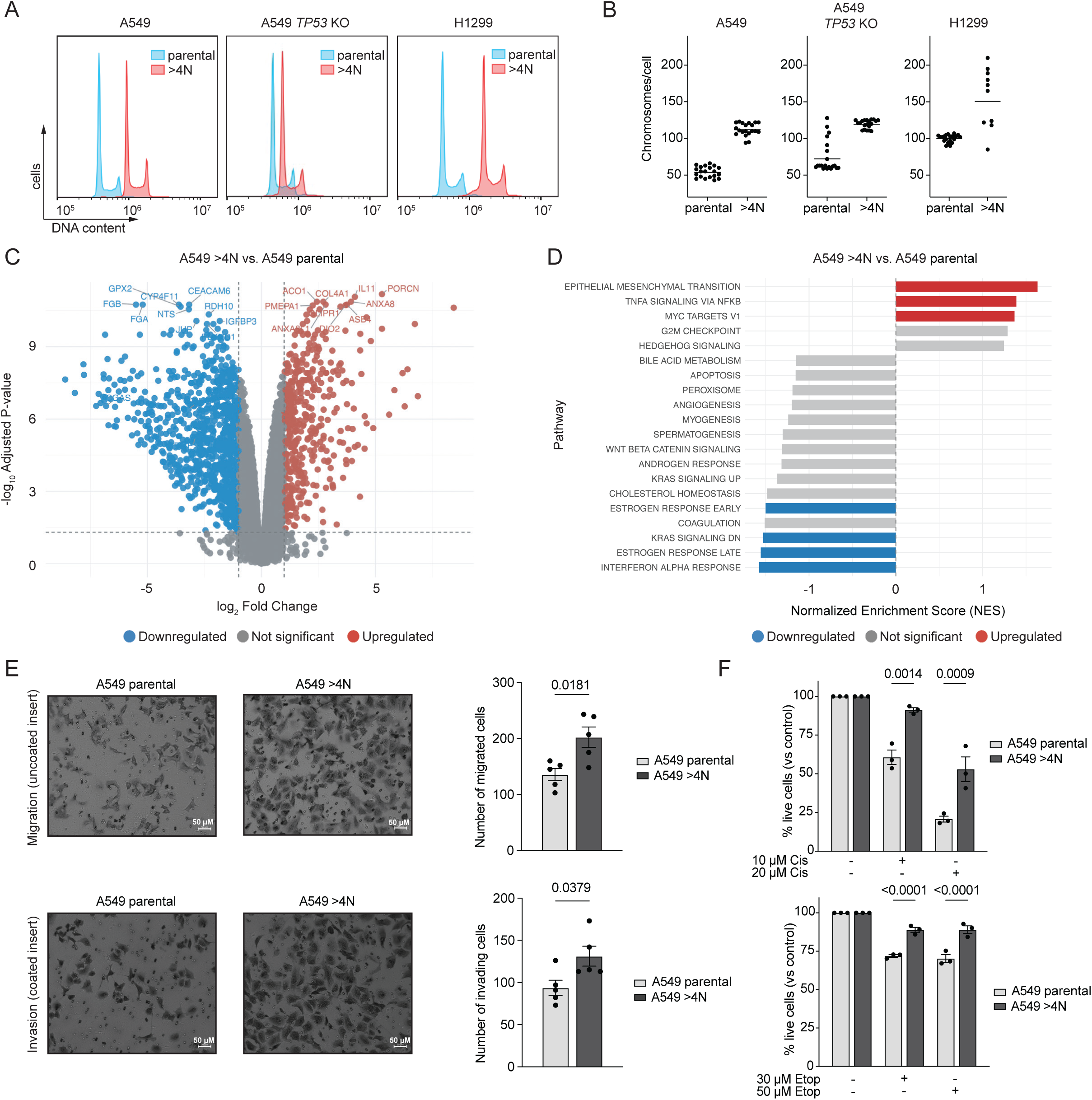
KIF11 inhibitor promotes mitotic slippage and subsequent formation of aggressive polyploid clones. **A**. DNA content analysis of parental and sorted polyploid >4N cell lines. Representative images of three independent experiments. **B**. Chromosome numbers of the indicated parental and sorted >4N cell lines assessed by karyotyping of 20 metaphase-arrested cells per cell line (n=10 for H1299 >4N). **C**. Differential gene expression in A549 >4N cell line compared to its parental cell line. Significantly differentially expressed genes are highlighted. **D**. Gene Set Enrichment Analysis of A549 >4N cell line compared to its parental cell line using the Hallmark gene sets. Normalized enrichment scores (NES) are shown. **E**. Trans-well migration (upper panel) and matrigel invasion (lower panel) assays of A549 parental and A549 >4N cells. Representative stained membranes (left) and quantification of cells from five random fields per insert (right). Data are presented as mean ± SEM of three independent experiments and were analyzed by using an unpaired, two-tailed Welch’s t-test. **F**. Viability of parental A549 and >4N A549 cell lines after 72 h of treatment with the indicated concentrations of cisplatin or etoposide. Data are presented as mean ± SEM of three independent experiments and were analyzed by two-way ANOVA followed by Tukey’s post hoc test for multiple comparisons. p values are indicated in the graphs.

We tested whether the >4N cancer cells remain responsive to KIF11i. Indeed, KIF11i was still able to induce mitotic arrest in polyploid cells (Figure S3C). Interestingly, we observed the emergence of a >8N population, indicating that these cells can again undergo slippage from mitotic arrest (Figure S3D). As for the parental cancer cell lines, slippage from mitotic arrest and gain of chromosomal content were both independent of the *TP53* status of the cells. This indicates that KIF11i causes mitotic arrest and subsequent slippage without efficient activation of the p53-dependent ploidy surveillance pathways involving PIDDosome driving caspase-2 activation (39, 40). Indeed, we did not observe PIDDosome activation and resulting efficient MDM2 cleavage in response to KIF11i treatment in *TP53* wild-type A549 and A549 >4N cells (Figure S3E). In contrast, and consistent with previous report (39), treatment with the aurora kinase inhibitor ZM447439 did induce readily detectable PIDDosome activation and efficient MDM2 cleavage in these cell lines (Figure S3E). Notably, expression of key PIDDosome components (PIDD1, RAIDD or Caspase 2) or the centriolar distal appendages protein ANKRD26 appeared unperturbed in the >4N cells (Figure S3F), suggesting inefficient clustering of centrosomes upon KIF11 inhibition (41).

To evaluate potential changes in signaling pathways in the isolated >4N cancer cell lines compared to their parental counterparts, we performed RNA sequencing analysis and assessed transcriptional differences at steady state. This revealed profound changes in gene expression in the >4N cells when compared to their parental cells (Figure 3C, S4A, B). Differential gene expression analysis identified 808 differentially expressed genes (DEGs) in A549 >4N (235 up/573 down), 429 DEGs in A549 *TP53* KO >4N (252 up/177 down), and 1,684 DEGs in H1299 >4N (721 up/963 down) (S4C and Table S2). These changes were also reflected in altered cellular signaling (Figure 3D and S4D, E). For example, A549 >4N cells showed significant upregulation of genes associated with invasiveness (epithelial-mesenchymal transition) and genes linked to pro-survival programs (i.e. TNFα signaling via NF-κB and MYC targets). Genes associated with interferon-α responses were significantly downregulated in the >4N cancer cells, indicating immune evasion (Figure 3D). In addition, numerous oncogene mRNAs were upregulated in individual polyploid cell lines (e.g. *ROS1* and *AXL* in A549 >4N cells, *KIT* and *MYCN* in A549 *TP53* KO >4N cells, *FGFR3* and *NOTCH3* in H1299 >4N cells) (Table S2). Several of the DEGs overlapped between the different >4N cell lines. For example, *BMF*, encoding a pro-apoptotic BH3-only protein which has been associated with the induction of death in mitosis (42, 43), was downregulated in A549 and H1299 >4N cell lines. A total of 14 genes (3 up and 11 down) were significantly altered across all >4N cell lines compared to parental cell lines (Figure S4F), including genes such as *TBX3* and *TGM2* which have previously been linked to cancer and poor patient survival (44, 45). Overall, these data indicate that the polyploid cells emerging after KIF11i treatment might acquire a more aggressive phenotype. Indeed, A549 >4N cells exhibited increased migratory and invasive capacity compared to their parental cells (Figure 3E). Moreover, when treated with chemotherapeutic drugs, such as cisplatin and etoposide, slipped A549 >4N cells showed significantly reduced killing compared to their parental cells (Figure 3F).

These findings indicate that KIF11i monotherapy may be insufficient to eliminate NSCLC cells and may in fact promote the emergence of more aggressive, therapy-resistant polyploid subclones.

### BCL-XL confers resistance to KIF11i-induced killing of lung cancer cells and promotes mitotic slippage and polyploidy

We next explored potential factors limiting KIF11i-induced mitotic cell death in NSCLC. BCL-2 family proteins such as pro-survival BCL-XL or MCL-1 and pro-apoptotic NOXA play important roles in regulating cell fate during impaired mitosis (25–27). Therefore, we evaluated the expression of these proteins in our panel of NSCLC cell lines (Figure 4A) and correlated it to their sensitivity to KIF11i-induced cell death (Figure 4B and S5A). We also analyzed KIF11 expression levels to evaluate its impact on sensitivity (Figure 4A and S5A). Expression of the proteins examined varied considerably between cell lines (Figure 4A). KIF11 levels showed moderate negative correlation with cell viability upon KIF11i treatment (Pearson r = -0.3784; Spearman rho = −0.4048) (Figure S5A). Of note, higher expression of BCL-XL was moderately associated with increased cell survival (Pearson r = 0.4722; Spearman rho = 0.3571) (Figure 4B), while the opposite effect was observed for MCL-1, whose levels were significantly correlated with reduced survival (Pearson r = -0.6415; Spearman rho = -0.7619, p = 0.0368) (Figure 4B). There was no association between the expression the NOXA, which preferentially binds and neutralizes MCL-1, and cell viability (Pearson r = 0.03069; Spearman rho = -0.3571) (Figure S5A).

**Figure 4.**
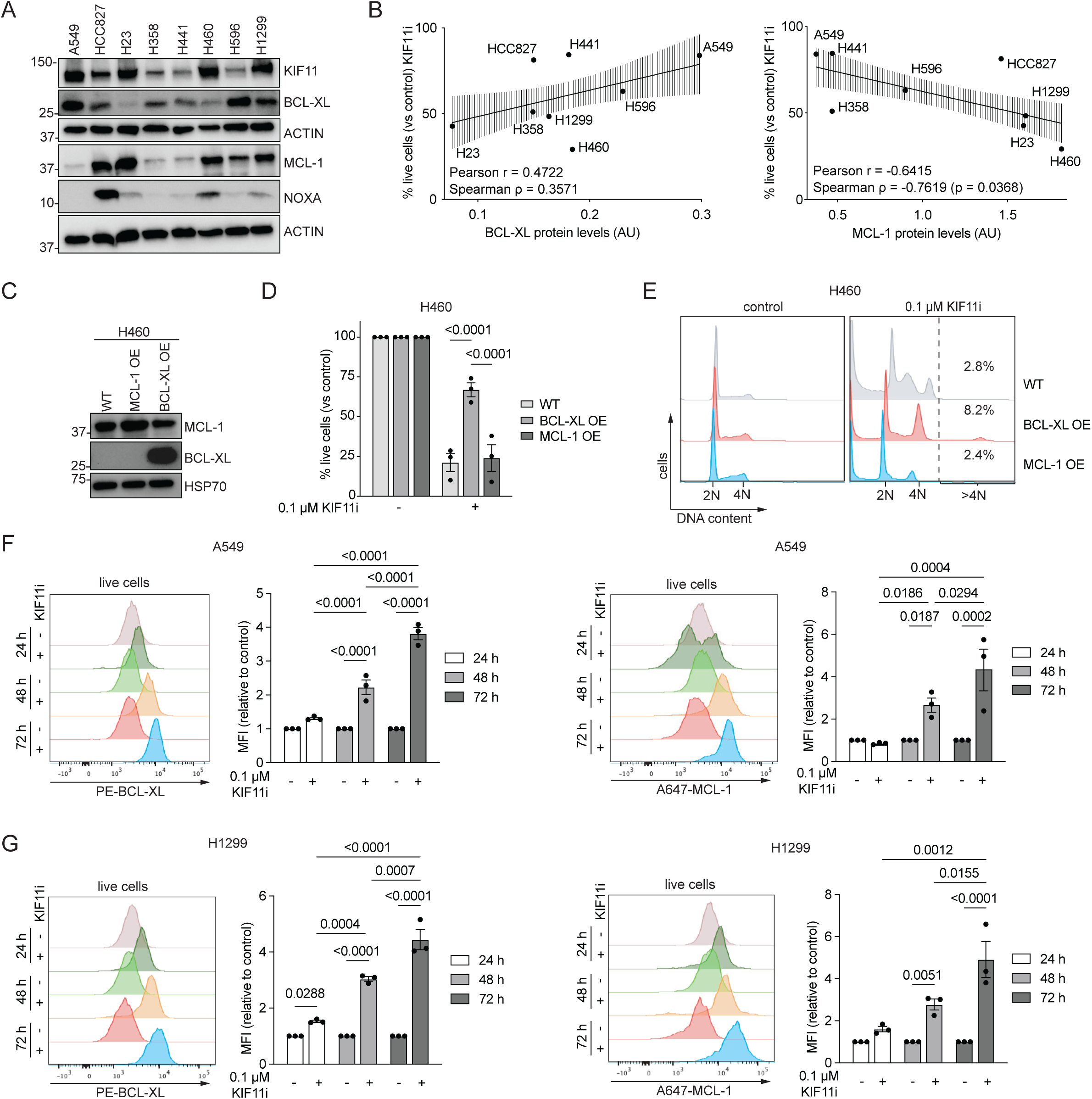
BCL-XL promotes survival, mitotic slippage and polyploidization of lung cancer cells following KIF11i treatment. **A**. KIF11, BCL-XL, MCL-1 and NOXA protein levels at steady-state in the indicated panel of NSCLC cell lines. Immunoblots shown are representative of two independent experiments. **B**. Correlation between BCL-XL (left panel) and MCL-1 (right panel) expression levels and KIF11i-induced cell death (72 h, 0.1 µM; see Figure 2B) across the indicated NSCLC cell lines with horizontal bands indicating 95% confidence. Correlations were assessed using Spearman and Pearson tests. **C**. Expression of BCL-XL and MCL-1 protein in parental H460 cells, and H460 cells ectopically overexpressing BCL-XL or MCL-1. Immunoblots shown are representative of three independent experiments. **D**. Viability of parental H460 cells and H460 cells overexpressing BCL-XL or MCL-1 following 72 h treatment with 0.1 µM KIF11i. **E**. DNA content analysis of parental or BCL-XL or MCL-1 overexpressing H460 cells after 72 h of treatment with 0.1 µM KIF11i. Representative images of three independent experiments are shown. **F** and **G**. Intracellular staining of BCL-XL and MCL-1 proteins in surviving A549 (F) and H1299 (G) cells after 24, 48 and 72 h of treatment with 0.1 µM KIF11i. Data in (D), (F), and (G) are presented as mean ± SEM of three independent experiments and were analyzed by two-way ANOVA followed by Tukey’s post hoc test for multiple comparisons. p values are indicated in the graphs.

To expand on these findings, we overexpressed BCL-XL or MCL-1 in the KIF11i sensitive cell lines H460 and H23 and analyzed the impact on the response to KIF11i (Figure 4C-E and S5B-D). Elevated BCL-XL significantly increased survival of KIF11i-treated cells (Figure 4D and S5C). In addition, DNA content analysis revealed that BCL-XL overexpression promoted G2/M phase arrest and the emergence of polyploid cells in presence of KIF11i when compared to parental cells (H460: 2.8% *vs* 8.2% >4N; H23: 6.3% *vs* 25.4% >4N) (Figure 4E and S5D). In contrast, we observed only minor impact of MCL-1 overexpression on survival and slippage from mitotic arrest (Figure 4D, E and S5C, D). However, both of these cancer cell lines have already high MCL-1 protein expression at steady-state. These findings indicate that pro-survival BCL-2 family proteins, in particular BCL-XL, play central roles for mitotic cell fate decision upon KIF11i treatment in NSCLC cells.

Next, we investigated the roles and regulation of pro-survival BCL-2 proteins in response to KIF11i treatment in more cell death-resistant and slippage-prone lung cancer cell lines. A549 cells, which mostly survive under KIF11i treatment (only ∼20% of cell death after 72 h treatment (Figure 2B)), showed a transient reduction in MCL-1 levels after 24 h of KIF11 inhibition, but its levels subsequently increased at 48 and 72 h. BCL-XL levels remained largely stable throughout the treatment period, with slightly increased levels seen at 24 h. H1299 cells, with medium sensitivity to KIF11i-induced killing (∼50% cell death; (Figure 2B)), showed strongly reduced expression of MCL-1 and BCL-XL after treatment with KIF11i compared to untreated control. This was accompanied by increased PARP cleavage revealing apoptotic cell death (Figure S5E).

To better understand the regulation of BCL-XL and MCL-1 during KIF11i treatment and to determine whether their abundance post-treatment explains why some cells survive while others die, we performed intracellular BCL-XL and MCL-1 protein staining in the lung cancer cells after KIF11i treatment. This approach allowed us to distinguish between dead and live cells. Interestingly, we found that in A549 cells, which show high viability even after 72 h of KIF11i treatment, BCL-XL and MCL-1 were significantly upregulated over time after KIF11i in both the live cell and bulk populations (Figure 4F and S5F). This increase was also evident in the live cell population of the medium-sensitive cell line H1299 (about 50 % cell death after 72 h KIF11i treatment) (Figure 4G), while the bulk population also containing the dying cells showed a marked reduction in both BCL-XL and MCL-1 at later time points (Figure S5G). This indicates that the surviving cells induce pro-survival protein expression after KIF11i treatment promoting their survival, while in dying cells the levels of BCL-XL and MCL-1 decline.

Overall, these observations indicate that high pre-existing levels of BCL-XL, and possibly the induction or stabilization of BCL-XL (and possibly also MCL-1) after KIF11 inhibition safeguard the survival of lung cancer cells, thereby facilitating mitotic slippage and formation of aggressive >4N subclones.

### Inhibition of BCL-XL or MCL-1 sensitizes lung cancer cells to KIF11i-induced cell death

Given the observed important roles of the pro-survival proteins BCL-XL (and to a lesser extent MCL-1) for protecting lung cancer cells from KIF11i induced killing, we evaluated the potential of co-targeting these pro-survival proteins and KIF11 to kill the more resistant cell lines. For this, we combined KIF11i with the BCL-XL or MCL-1 targeting BH3 mimetic compounds A-1331852 (BCL-XLi) or S63845 (MCL-1i), respectively, or the BCL-XL PROTAC degrader DT2216. All cancer cell lines tested were not killed by BCL-XL inhibition on its own, and most cell lines were also resistant to the MCL-1 inhibitor (MCL-1i) (Figure S6A, B). Notably, the lung cancer cell lines that were killed when treated with an MCL-1 inhibitor were also sensitive to KIF11 inhibition alone (Figure 2B and S6B). Combining the KIF11 inhibitor with the BCL-XLi or a BCL-XL PROTAC degrader resulted in substantial killing of all lung cancer cell lines tested (A549, A549 *TP53* KO, H358 and H1299) (Figure 5A and S6C). The MCL-1i also cooperated with the KIF11i in killing lung cancer cells, albeit to a lesser extent compared to the BCL-XLi and also in only some cell lines, in particular the H358 cells (Figure 5A and S6C). We also tested the sensitivity of the >4N lung cancer cell lines to these drug combinations. As their parental counterparts, the >4N cells retained the reported dependency on multiple pro-survival proteins (46) (Figure S6D). Co-treatment with the KIF11i plus the BCL-XLi or the BCL-XL PROTAC significantly potentiated the killing of all >4N cell lines (A549 >4N, A549 *TP53* KO >4N, H1299 >4N), whereas MCL-1 inhibition only significantly augmented killing of H1299 >4N cells (Figure S6E). Similar to the NSCLC cell lines, the combination of KIF11i and BCL-XLi or the BCL-XL degrader

**Figure 5.**
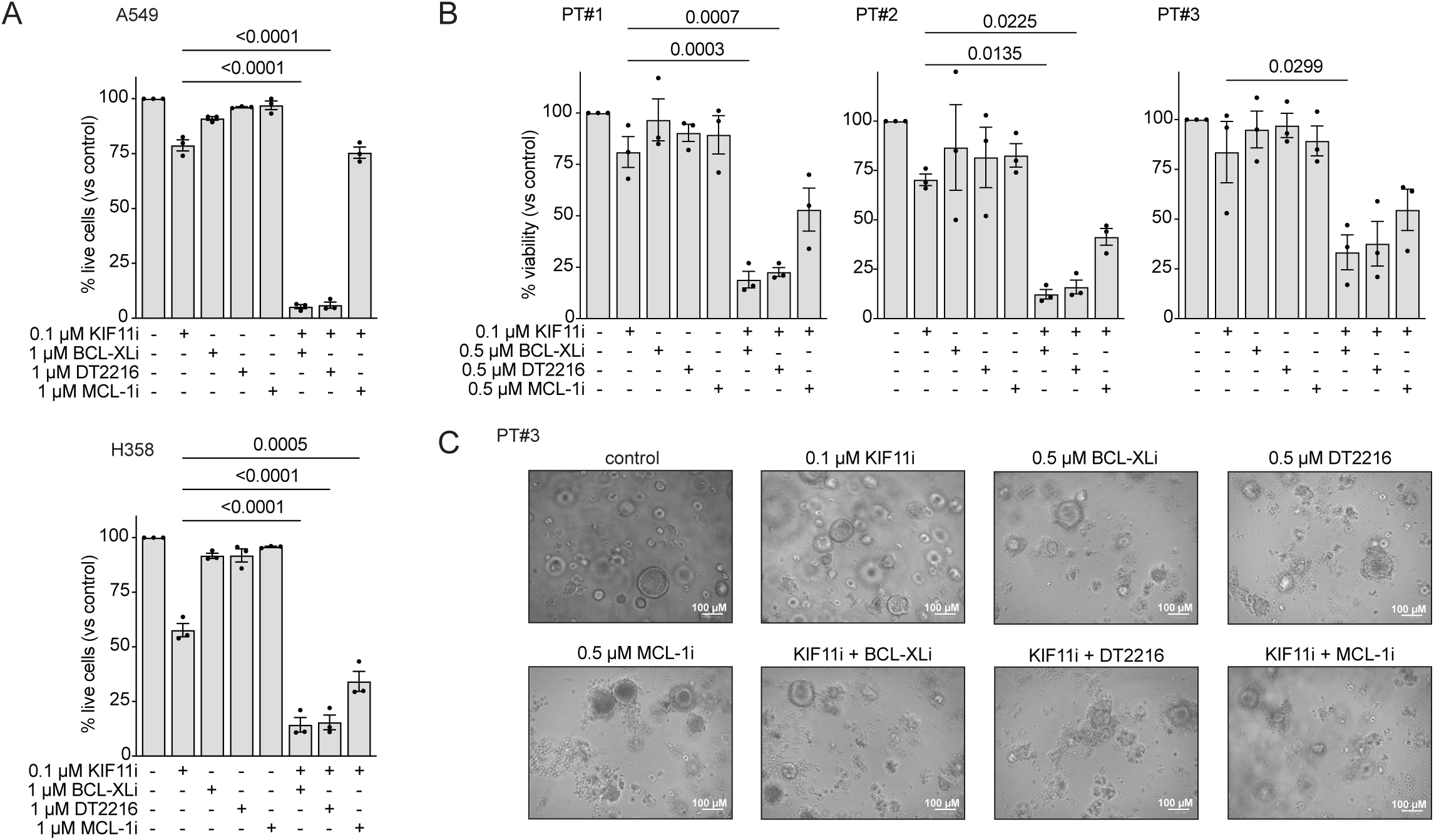
Targeting BCL-XL or to a lesser extent MCL-1 sensitizes NSCLC cell lines and primary cells to KIF11i-induced killing. **A**. Viability of the indicated NSCLC cell lines assessed by Annexin V/PI staining followed by flow cytometric analysis after 72 h of treatment with 0.1 µM KIF11i, 1 µM BCL-XLi (A-1331852), 1 µM BCL-XL PROTAC degrader (DT2216) or 1 µM MCL-1i (S63845) alone or with the indicated combinations of agents. **B**. Viability of patient-derived organoids measured by using the CellTiter-Glo® 3D Cell Viability Assay after 72 h treatment with the compounds listed in (A). Data in (A) and (B) are presented as mean ± SEM of three independent experiments. Data were analyzed by one-way ANOVA followed by Tukey’s post hoc test for multiple comparisons. Relevant significant post-hoc p values are shown in the graphs. **C**. Representative images of patient-derived organoids form PT#3 after 72 h treatment with 0.1 µM KIF11i, 0.5 µM BCL-XLi (A-1331852), 0.5 µM BCL-XL PROTAC degrader (DT2216), and 0.5 µM MCL-1i (S63845) alone or with the indicated combinations of agents.

DT2216 significantly reduced the survival of four patient-derived primary NSCLC 3D cultures, while all single agent treatments had only minor impact (Figure 5B, C and S6F). Notably, the strong increase of KIF11i-induced killing by BCL-XL targeting was observed across a genetically diverse cohort (Figure S2D). For example, patient sample PT#1 was *TP53*-mutant, PT#2 harbored a *KEAP1* mutation, and PT#3 carried a *STK11* mutation. In addition, PT#2 and PT#3 were derived from patients who had received prior chemo-immuno therapy. The MCL-1i also increased KLF11i treatment induced killing of patient-derived NSCLC cells, but this did not reach statistical significance (Figure 5B, C and S6F).

Collectively, these findings demonstrate that co-targeting BCL-XL, and to a lesser extent MCL-1, markedly enhances tumor cell killing by KIF11i treatment, increasing its therapeutic potential.

### BCL-XL and MCL-1 inhibition induces cell death at distinct stages of prolonged mitotic arrest and slippage following KIF11 inhibition

Given the dynamic regulation of pro-survival proteins during mitosis (47), we hypothesized that BCL-XL or MCL-1 play temporally distinct roles in regulating cell fate upon KIF11i induced mitotic arrest, thereby creating stage-specific vulnerabilities. In a whole-genome CRISPR gene knock-out sensitization screen against MCL-1i, we found KIF11-targeting sgRNAs among the most depleted (Figure S7A, Table S3). This indicates that under certain conditions or timings (for example, prolonged KIF11 targeting) even A549 cells can become vulnerable to MCL-1 inhibition.

To evaluate this further, we utilized brightfield time-lapse microscopic analysis over 72 h in presence of KIF11i alone or in combination with inhibitors of BCL-XL or MCL-1. Individual cells were then tracked to determine whether they underwent normal cell division (mitosis), died during mitosis, underwent prolonged mitotic arrest and exited without cytokinesis (mitotic slippage) or died during interphase. As expected, KIF11 inhibition alone induced robust mitotic slippage in A549 cells, with only a minority of the cells undergoing cell death in mitosis (Figure 6A). While single treatment with BCL-XLi, BCL-XL PROTAC or MCL-1i had only minor effect on mitotic cell fate, their combination with KIF11i revealed stage-specific effects. Inhibition or degradation of BCL-XL promoted substantial cell death in mitosis in nearly all cells evaluated. In contrast, inhibition of MCL-1 induced cell death in a large proportion of cells slipping from prolonged mitotic arrest and entering interphase without completing cytokinesis (Figure 6A). Similar observations were made for the medium sensitive cell line H358, with only the percentages of cells undergoing cell death in mitosis being higher in KIF11i treated cells (Figure S7B).

**Figure 6.**
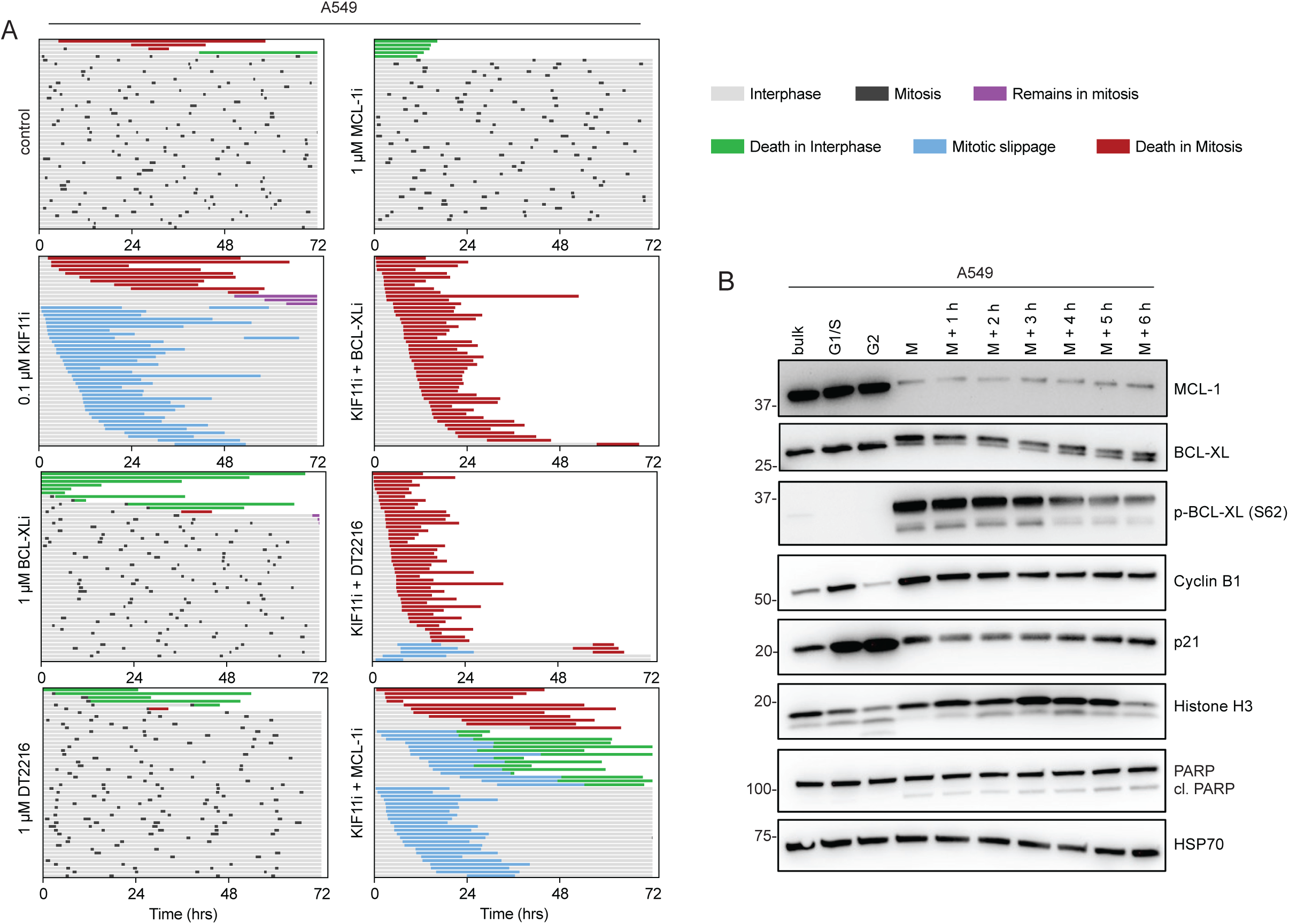
Targeting BCL-XL and MCL-1 triggers cell death at distinct cell stages after KIF11i-induced mitotic arrest and slippage. **A**. Cell fate profiles of A549 cells following 72 h of treatment with 0.1 µM KIF11i, 1 µM BCL-XLi (A-1331852), 1 µM BCL-XL PROTAC degrader (DT2216), 1 µM MCL-1i (S63845), or the indicated combinations of agents. Cells were imaged every 10 min and 50 cells/condition were randomly tracked and cell fate assessed according to cell morphology. **B**. Immunoblot analysis of A549 cells synchronized at different stages. Representative blot of three independent experiments. G1/S synchronization was achieved by a double-thymidine block. G2/M enrichment was achieved by mitotic shake-off after 24 h treatment with 0.1 µM KIF11i. Floating cells were collected as the mitotic fraction and attached cells as the G2 fraction. Isolated mitotic cells were either harvested immediately (M) or released into KIF11i-containing medium for additional harvesting times (M+n) to evaluate changes during extended mitotic arrest.

To investigate the underlying mechanisms of the distinct vulnerabilities during KIF11i-induced mitotic arrest, we synchronized A549 cells at different cell cycle stages (G1/S, G2, mitosis) and evaluated the expression levels of BCL-XL and MCL-1 by immunoblotting. As previously reported (48), MCL-1 levels were high during G1/S and G2 arrest (lanes 2 and 3) but substantially reduced during drug induced mitotic arrest (lanes 4-10) (Figure 6B). Increased levels of cyclin B1 and total histone H3 (which correlates with the amount of DNA) confirmed mitotic arrest. The levels of BCL-XL remained relatively stable across the different cell cycle stages, but we detected increased levels of Serine 63 phosphorylated BCL-XL in cells in mitotic arrest (Figure 6B). This phosphorylation was reported to inactivate the pro-survival function of BCL-XL (49). Of note, the levels of Serine 63 phosphorylated BCL-XL declined during prolonged mitotic arrest (lanes 8-10; Figure 6B).

These data indicate a dynamic regulation of the expression and pro-survival activity of MCL-1 and BCL-XL during mitotic arrest, which creates the observed cell cycle stage specific dependencies on the individual pro-survival proteins after KIF11i treatment.

## Discussion

NSCLC remains a major cause of cancer-related mortality globally (1). Although advances in targeted therapies and immunotherapies have improved outcome for some NSCLC patient subgroups, durable responses continue to be limited by the lack of targetable driver mutations and rapid development of drug resistance (2–4). Conventional chemotherapy, including taxanes, therefore remains an important therapy backbone for advanced disease (4, 6). However, this often only provides modest survival benefit and is associated with substantial toxicity to healthy tissues (7). This highlights the need for the identification of new therapeutic targets and the development of more effective and tolerable treatment strategies in NSCLC. Here, we investigated the potential of KIF11 as a new therapeutic target.

KIF11 is a mitosis-specific kinesin that is involved in the formation of bipolar spindles that are required for separation of duplicated chromosomes during mitosis and successful cell division (9).

KIF11 has been reported to be overexpressed in different cancer entities, including colorectal, pancreatic, hepatocellular carcinoma, and its overexpression was associated with inferior patient outcome (10). We observed increased expression of KIF11 in tumors of LUAD patients. High levels of KIF11 were associated with significantly poorer overall survival, consistent with reports on KIF11 being a potential hub gene in LUAD (50).

Inhibition of KIF11 leads to formation of monopolar spindles and chromosome clustering at the center, causing spindle assembly checkpoint mediated mitotic arrest; this can trigger apoptosis if it persists too long (9). Several generations of KIF11 inhibitors have been developed (14–16). The selective inhibitor filanesib has produced partial clinical responses as monotherapy in advanced solid and hematologic cancers, and complete responses in combination with bortezomib and dexamethasone for multiple myeloma (51, 52). However, the potential of pharmacological targeting KIF11 in NSCLC remains largely unexplored. Our data show that all NSCLC cell lines were highly sensitive to KIF11 inhibition, showing rapid and strong induction of mitotic arrest. However, the extent of subsequent cell death was highly variable and often limited, including in patient derived primary NSCLC cells. We also observed the emergence of lung cancer cells with increased ploidy (>4N). This occurred independent of the *TP53* status, and without substantial p53 activation, of the lung cancer cells. This indicates that the slipped cells may evade activation of the PIDDosome regulated p53-dependent ploidy surveillance pathway, that can eliminate potentially dangerous polyploid cells (40). The PIDDosome senses abnormal centrosome numbers (39, 40). As we observed only inefficient activation of the PIDDososme, this indicates that KIF11 inhibition induced cytokinesis failure and mitotic slippage do not allow clustering of centrosomes, needed for pathway activation (41). Of note, recent studies showed that newly formed polyploid cells can rapidly evolve and lose extra centrosomes, while retaining their duplicated chromosomes (53).

Matched polyploid lung cancer cell lines exhibited significantly altered transcriptional programs associated with enhanced cell survival, therapy resistance, invasiveness and immune evasion, supporting more aggressive features. Accordingly, >4N lung cancer cells displayed increased migratory and invasive features, and reduced sensitivity to chemotherapeutics. These findings are consistent with the association of genome doubling with more aggressive tumor features and poorer clinical outcomes (54).

The emergence of aggressive lung cancer clones after KIF11 monotherapy would ultimately lead to adverse outcome for patients. This is consistent with the broader observation that mitotic slippage is a major mechanism by which cancer cells evade anti-mitotic therapy and acquire drug resistance (55). While different anti-mitotic drugs may induce a similar degree of cell death during mitotic arrest, their capacities in triggering cell death after mitotic slippage seems to be variable. For example, paclitaxel is more potent in inducing post-mitotic arrest slippage cell death than KIF11i, as it promotes formation of multiple small nuclei, robust p53 activation and a strong DNA damage response (56). In contrast, cells slipping after KIF11i treatment typically have one large nucleus and absent or minimal p53 activation and DNA damage signaling (56), in line with our observations. The observation that taxane resistant cancer cells remain sensitive to KIF11 inhibition (57, 58) further highlights the mechanistic differences and the potential therapeutic opportunity of using KIF11 inhibitors in taxane resistant cancers. While taxanes are associated with numerous dose-limiting toxicities to healthy tissues, including peripheral neuropathy, clinical studies on KIF11 inhibitors report only minimal clinically manageable myelosuppression (51, 52). This may expand the therapeutic window for combination therapies, needed to prevent the formation of aggressive, polyploid subclones post-KIF11i treatment.

The balance between pro-apoptotic and pro-survival BCL-2 family members determines cell fate during impaired mitosis (25–27). We observed that NSCLC cells with high basal BCL-XL expression exhibited increased survival during KIF11i treatment, promoting mitotic slippage. In contrast, higher basal levels of MCL-1 and dependency on this pro-survival protein were associated with increased sensitivity to KIF11i induced cancer cell killing. This is in line with findings in hematologic cancers as well as data from a clinical trial showing that multiple myeloma patients with 1q amplification (which harbors the *MCL-1* locus) responded better to KIF11 inhibitor treatment compared to patients with multiple myeloma that lack this chromosomal abnormality (52, 59). MCL-1 provides short-term survival benefit, but it is rapidly degraded under persistent stress (48). Consequently, cells dependent on MCL-1 are vulnerable during prolonged mitotic arrest, such as after KIF11i treatment, when the levels of this pro-survival protein diminish and the levels of certain pro-apoptotic BH3-only proteins increase (25). This indicates that, at least in NSCLC cells, pre-existing levels of BCL-XL and MCL-1 are important determinants of cell fate following extended mitotic arrest. Of note, we observed that NSCLC cells surviving KIF11i treatment increase the expression of both pro-survival proteins, likely further promoting their survival.

Combining KIF11i with a BCL-XL inhibitor or a BCL-XL PROTAC induced considerable killing across all NSCLC cell lines and primary LUAD samples tested, regardless of driver mutations or p53 status. Combined targeting of KIF11 and MCL-1 also enhanced cancer cell death, but this was context (cell line) dependent, and the effects were overall weaker and more variable than for co-targeting of BCL-XL. Our data reveal temporally distinct vulnerabilities to blockade of BCL-XL *versus* MCL-1 following KIF11 inhibition. KIF11 inhibition induces prolonged mitotic arrest during which MCL-1 levels naturally decline, and this instils a low apoptotic threshold. This creates a BCL-XL dependence and, accordingly, inhibition or degradation of BCL-XL induces robust cell death in this cell cycle stage. As reported previously, BCL-XL retains significant activity in mitosis despite its phosphorylation which reportedly reduces its pro-survival activity (25). Previous work showed that sensitivity to BCL-XL inhibitors rapidly declines after mitotic slippage (60). During mitotic slippage, these dynamics in expression of different pro-survival BCL-2 proteins and activity likely create only a transient and heterogenous post-slippage MCL-1 dependency. This may explain the only modest and context dependent benefit of MCL-1 co-targeting with KIF11 inhibition. Notably, slipped lung cancer cells were able to undergo slippage again. Thus, co-targeting MCL-1 alongside KIF11 inhibition might have stronger impact during prolonged KIF11 inhibition, which is also supported by our CRISPR screen data. However, clinical translation of MCL-1 inhibitors may be challenging because of their dose-limiting toxicities of currently clinically evaluated agents (61).

Overall, our findings prioritize the combination of KIF11 inhibition with BCL-XL blockade for treatment of NSCLC. The KIF11i induced mitotic arrest can last for many hours (sometimes >48 h in our time-lapse data), providing a prolonged window of BCL-XL dependence. Moreover, several studies have documented substantial efficacy of BCL-XL in compensating for MCL-1 loss (27, 62), additionally highlighting the preference for pharmacological BCL-XL targeting. The use of BCL-XL PROTACs, such as DT2216 (30), may provide a therapeutic strategy to target this pro-survival protein clinically while avoiding the dose-limiting thrombocytopenia associated with BCL-XL targeting BH3 mimetics such as A-1155463 and A-1331852 (63, 64). However, this needs to be further evaluated in *in vivo* studies. Data from Qin et al highlight the potential of DT2216 to overcome chemoresistance in solid tumors (65).

In summary, KIF11 represents an attractive therapeutic target in NSCLC, and its inhibition effectively induces mitotic arrest. However, incomplete cancer cell killing and the emergence of clones with altered ploidy and more aggressive, therapy resistant features may hamper its potential as monotherapy. Nevertheless, KIF11 inhibition creates transient dependencies on selected pro-survival BCL-2 proteins that can be exploited by targeting BCL-XL (and to a lesser extent MCL-1) to enhance the killing of lung cancer cells and prevent the emergence of polyploid aggressive clones. BCL-XL co-targeting was most consistently efficient across diverse NSCLC models, supporting further investigation of KIF11 inhibitors combined with platelet sparing BCL-XL degraders as a novel therapeutic strategy for NSCLC.

## Acknowledgments

The authors thank Bettina Flasch and Sophie Kienreich for their technical support. Cell sorting was performed at the Flow Cytometry Core Facility of the Center for Medical Research, Medical University of Graz. We acknowledge the contribution of the Division of Thoracic and Hyperbaric Surgery and Diagnostic and the Research Institute of Pathology, Medical University of Graz, Austria for providing access to primary samples. A.B. is a recipient of a DOC Fellowship (#27379) of the Austrian Academy of Sciences at the Division of Oncology, Medical University of Graz. M.A.D. was supported by the START-Funding-Program of the Medical University of Graz. This research was also supported by funds from MEFOgraz and the Verein für Krebskranke an der Medizinischen Universitätsklinik Graz. A.S. is supported by an NHMRC (National Health and Medical Research Council) Investigator grant (#1020363), an NHMRC Synergy grant (#2010275) and a CCV (Cancer Council Victoria) grant-in-Aid.

P.J.J. was supported by EU HORIZON-WIDERA-2023-ACCESS-02 #101160061 (ZAP Cancer), FWF #P37275, and FWF RU5659 TARGET-MPN: HE6233/15-1 Multilateral Initiatives #I6944.

## Author contribution

A.B.: Conceptualization; Methodology; Investigation; Validation; Formal analysis; Data curation; Visualization; Supervision; Funding acquisition; Writing – original draft; Writing – review & editing. M.A.D.: Conceptualization; Validation; Formal analysis; Supervision; Funding acquisition; Writing – original draft; Writing – review & editing. K.C. and M.S.: Software; Data curation; Investigation; Formal analysis; Writing – review & editing. P.F. and D.R.: Methodology; Investigation; Data curation; Formal analysis; Writing – review & editing. S.H., J.K., A.V., M.J.H., A.S, P.J.J.: Resources; Methodology; Validation; Writing – review & editing.

## Data availability

TCGA-LUAD RNA-seq are available at Broad GDAC Firehose archive through Firebrowse (http://firebrowse.org/?cohort=LUAD&download_dialog=true Illumina HiSeq RNASeqV2, Level 3, RSEM_genes). Somatic variants and GISTIC copy-number variants datasets are available through UCSC Xena as GDC-PANCAN.mutect2_snv.tsv and GDC-PANCAN.gistic.tsv, respectively (https://xenabrowser.net/datapages/?cohort=GDC%20TCGA%20Lung%20Adenocarcinoma%20(LUAD)&removeHub=https%3A%2F%2Fxena.treehouse.gi.ucsc.edu%3A443). CPTAC-LUAD KIF11 protein measurements were obtained from the Human Protein Atlas (https://www.proteinatlas.org/ENSG00000138160-KIF11/cancer/lung+cancer). LuCa single-cell data were obtained from “The single-cell lung cancer atlas (LuCA) - extended atlas”, available through CZ CELLxGENE Discover (https://cellxgene.cziscience.com/collections/edb893ee-4066-4128-9aec-5eb2b03f8287). This study makes use of data generated by The TRAcking Non-small Cell Lung Cancer

Evolution Through Therapy (Rx) (TRACERx) Consortium and provided by the UCL Cancer Institute and The Francis Crick Institute. The TRACERx study is sponsored by University College London, funded by Cancer Research UK and coordinated through the Cancer Research UK and UCL Cancer Trials Centre. TRACERx RNA-seq data are deposited in the European Genome-phenome Archive under EGAC00001000632; access requires approval from the TRACERx Data Access Committee and a data access agreement. DepMap cell line metadata, containing lineage and subtype annotations, were downloaded from the DepMap portal (version 26Q1) via the download page (https://depmap.org/portal/data_page/?tab=allData). Viability data from the Harmonized PRISM Repurposing Secondary Screen (37), version 25Q2, were retrieved from the same page.

All other relevant data are provided within the article and its accompanying Supplementary Data, or have been published and are publicly available. The mRNA raw sequencing data and the data from the CRISPR screen will be deposited in the Gene Expression Omnibus (GEO) upon publication.

## References

1. Bray F, Laversanne M, Sung H, Ferlay J, Siegel RL, Soerjomataram I, et al. Global cancer statistics 2022: GLOBOCAN estimates of incidence and mortality worldwide for 36 cancers in 185 countries. CA Cancer J Clin. 2024;74(3):229-63.

2. Friedlaender A, Perol M, Banna GL, Parikh K, Addeo A. Oncogenic alterations in advanced NSCLC: a molecular super-highway. Biomark Res. 2024;12(1):24.

3. Cancer Genome Atlas Research N. Comprehensive molecular profiling of lung adenocarcinoma. Nature. 2014;511(7511):543-50.

4. Howlader N, Forjaz G, Mooradian MJ, Meza R, Kong CY, Cronin KA, et al. The Effect of Advances in Lung-Cancer Treatment on Population Mortality. N Engl J Med. 2020;383(7):640–9.

5. Russo A, Javey M, Huang RSP, Yaung SJ, Kaplan B, Hiemenz MC, et al. Molecular Profiling Across 80,000 Patients With Lung Cancer. J Thorac Oncol. 2026;21(8):103695.

6. Riely GJ, Wood DE, Aisner DL, Axtell AL, Bauman JR, Bharat A, et al. Non-Small Cell Lung Cancer, Version 4.2026, NCCN Clinical Practice Guidelines In Oncology. J Natl Compr Canc Netw. 2026;24(4).

7. Mountzios G, Naidoo J, Wang C, Creelan BC, Trotier DC, Campbell TC, et al. Beyond Chemoimmunotherapy in Advanced Non-Small Cell Lung Cancer: New Frontiers, New Challenges. Am Soc Clin Oncol Educ Book. 2024;44(3):e432526.

8. Mosca L, Ilari A, Fazi F, Assaraf YG, Colotti G. Taxanes in cancer treatment: Activity, chemoresistance and its overcoming. Drug Resist Updat. 2021;54:100742.

9. Kapitein LC, Peterman EJ, Kwok BH, Kim JH, Kapoor TM, Schmidt CF. The bipolar mitotic kinesin Eg5 moves on both microtubules that it crosslinks. Nature. 2005;435(7038):114–8.

10. Guo X, Zhou L, Wu Y, Li J. KIF11 As a Potential Pan-Cancer Immunological Biomarker Encompassing the Disease Staging, Prognoses, Tumor Microenvironment, and Therapeutic Responses. Oxid Med Cell Longev. 2022;2022:2764940.

11. Hernandez-Garcia S, San-Segundo L, Gonzalez-Mendez L, Corchete LA, Misiewicz-Krzeminska I, Martin-Sanchez M, et al. The kinesin spindle protein inhibitor filanesib enhances the activity of pomalidomide and dexamethasone in multiple myeloma. Haematologica. 2017;102(12):2113–24.

12. Gampa G, Kenchappa RS, Mohammad AS, Parrish KE, Kim M, Crish JF, et al. Enhancing Brain Retention of a KIF11 Inhibitor Significantly Improves its Efficacy in a Mouse Model of Glioblastoma. Sci Rep. 2020;10(1):6524.

13. Purcell JW, Davis J, Reddy M, Martin S, Samayoa K, Vo H, et al. Activity of the kinesin spindle protein inhibitor ispinesib (SB-715992) in models of breast cancer. Clin Cancer Res. 2010;16(2):566–76.

14. Holen KD, Belani CP, Wilding G, Ramalingam S, Volkman JL, Ramanathan RK, et al. A first in human study of SB-743921, a kinesin spindle protein inhibitor, to determine pharmacokinetics, biologic effects and establish a recommended phase II dose. Cancer Chemother Pharmacol. 2011;67(2):447–54.

15. Blagden SP, Molife LR, Seebaran A, Payne M, Reid AH, Protheroe AS, et al. A phase I trial of ispinesib, a kinesin spindle protein inhibitor, with docetaxel in patients with advanced solid tumours. Br J Cancer. 2008;98(5):894–9.

16. Lee HC, Shah JJ, Feng L, Manasanch EE, Lu R, Morphey A, et al. A phase 1 study of filanesib, carfilzomib, and dexamethasone in patients with relapsed and/or refractory multiple myeloma. Blood Cancer J. 2019;9(10):80.

17. Newton K, Strasser A, Kayagaki N, Dixit VM. Cell death. Cell. 2024;187(2):235–56.

18. Conrad M, Strasser A, Jost PJ, Yuan J, Shao F, Vandenabeele P, et al. Cell death in cancer. Cell. 2026;189(8):2322–56.

19. Beroukhim R, Mermel CH, Porter D, Wei G, Raychaudhuri S, Donovan J, et al. The landscape of somatic copy-number alteration across human cancers. Nature. 2010;463(7283):899–905.

20. Campbell KJ, Tait SWG. Targeting BCL-2 regulated apoptosis in cancer. Open Biol. 2018;8(5).

21. Adams JM, Cory S. The BCL-2 arbiters of apoptosis and their growing role as cancer targets. Cell Death Differ. 2018;25(1):27–36.

22. Dunne PD, Coleman HG, Bankhead P, Alderdice M, Gray RT, McQuaid S, et al. Bcl-xL as a poor prognostic biomarker and predictor of response to adjuvant chemotherapy specifically in BRAF-mutant stage II and III colon cancer. Oncotarget. 2018;9(17):13834–47.

23. Scherr AL, Gdynia G, Salou M, Radhakrishnan P, Duglova K, Heller A, et al. Bcl-xL is an oncogenic driver in colorectal cancer. Cell Death Dis. 2016;7(8):e2342.

24. Amundson SA, Myers TG, Scudiero D, Kitada S, Reed JC, Fornace AJ, Jr. An informatics approach identifying markers of chemosensitivity in human cancer cell lines. Cancer Res. 2000;60(21):6101–10.

25. Haschka MD, Soratroi C, Kirschnek S, Hacker G, Hilbe R, Geley S, et al. The NOXA-MCL1-BIM axis defines lifespan on extended mitotic arrest. Nat Commun. 2015;6:6891.

26. Haschka MD, Karbon G, Soratroi C, O’Neill KL, Luo X, Villunger A. MARCH5-dependent degradation of MCL1/NOXA complexes defines susceptibility to antimitotic drug treatment. Cell Death Differ. 2020;27(8):2297–312.

27. Yu CY, Yeung TK, Fu WK, Poon RYC. BCL-XL regulates the timing of mitotic apoptosis independently of BCL2 and MCL1 compensation. Cell Death Dis. 2024;15(1):2.

28. Rizzotto D, Zierhut C, Villunger A. Mitotic errors as triggers of cell death and inflammation. Nat Cell Biol. 2026;28(1):21–34.

29. Diepstraten ST, Anderson MA, Czabotar PE, Lessene G, Strasser A, Kelly GL. The manipulation of apoptosis for cancer therapy using BH3-mimetic drugs. Nat Rev Cancer. 2022;22(1):45–64.

30. Mahadevan D, Barve M, Mahalingam D, Parekh J, Kurman M, Strauss J, et al. First in human phase 1 study of DT2216, a selective BCL-xL degrader, in patients with relapsed/refractory solid malignancies. J Hematol Oncol. 2025;18(1):98.

31. Li Z, Yu L, Chen D, Meng Z, Chen W, Huang W. Protocol for generation of lung adenocarcinoma organoids from clinical samples. STAR Protoc. 2021;2(1):100239.

32. Jamal-Hanjani M, Wilson GA, McGranahan N, Birkbak NJ, Watkins TBK, Veeriah S, et al. Tracking the Evolution of Non-Small-Cell Lung Cancer. N Engl J Med. 2017;376(22):2109–21.

33. Cancer Genome Atlas Research N, Weinstein JN, Collisson EA, Mills GB, Shaw KR, Ozenberger BA, et al. The Cancer Genome Atlas Pan-Cancer analysis project. Nat Genet. 2013;45(10):1113-20.

34. Rudnick PA, Markey SP, Roth J, Mirokhin Y, Yan X, Tchekhovskoi DV, et al. A Description of the Clinical Proteomic Tumor Analysis Consortium (CPTAC) Common Data Analysis Pipeline. J Proteome Res. 2016;15(3):1023–32.

35. Salcher S, Sturm G, Horvath L, Untergasser G, Kuempers C, Fotakis G, et al. High-resolution single-cell atlas reveals diversity and plasticity of tissue-resident neutrophils in non-small cell lung cancer. Cancer Cell. 2022;40(12):1503–20.e8.

36. Sasaki K, Takahashi S, Ouchi K, Otsuki Y, Wakayama S, Ishioka C. Different impacts of TP53 mutations on cell cycle-related gene expression among cancer types. Sci Rep. 2023;13(1):4868.

37. Corsello SM, Nagari RT, Spangler RD, Rossen J, Kocak M, Bryan JG, et al. Discovering the anti-cancer potential of non-oncology drugs by systematic viability profiling. Nat Cancer. 2020;1(2):235–48.

38. Lee S, Lim J, Bhin J. Translating whole-genome doubling into precision medicine in cancer. Mol Oncol. 2026;20(10):2490–509.

39. Fava LL, Schuler F, Sladky V, Haschka MD, Soratroi C, Eiterer L, et al. The PIDDosome activates p53 in response to supernumerary centrosomes. Genes Dev. 2017;31(1):34–45.

40. Rizzotto D, Vigorito V, Rieder P, Gallob F, Moretta GM, Soratroi C, et al. Caspase-2 kills cells with extra centrosomes. Sci Adv. 2024;10(44):eado6607.

41. Burigotto M, Mattivi A, Migliorati D, Magnani G, Valentini C, Roccuzzo M, et al. Centriolar distal appendages activate the centrosome-PIDDosome-p53 signalling axis via ANKRD26. EMBO J. 2021;40(4):e104844.

42. Vaz S, Ferreira FJ, Macedo JC, Leor G, Ben-David U, Bessa J, et al. FOXM1 repression increases mitotic death upon antimitotic chemotherapy through BMF upregulation. Cell Death Dis. 2021;12(6):542.

43. Puthalakath H, Villunger A, O’Reilly LA, Beaumont JG, Coultas L, Cheney RE, et al. Bmf: a proapoptotic BH3-only protein regulated by interaction with the myosin V actin motor complex, activated by anoikis. Science. 2001;293(5536):1829–32.

44. Zhang Z, Wu Y, Fu J, Yu X, Su Y, Jia S, et al. Proteostatic reactivation of the developmental transcription factor TBX3 drives BRAF/MAPK-mediated tumorigenesis. Nat Commun. 2024;15(1):4108.

45. Lahusen A, Minhofer N, Lohse KA, Blechner C, Lindenmayer J, Eiseler T, et al. Pancreatic cancer cell-intrinsic transglutaminase-2 promotes T cell suppression through microtubule-dependent secretion of immunosuppressive cytokines. J Immunother Cancer. 2025;13(1).

46. Wu L, Budak B, Ofogo O, Jazaeri Jouneghani A, JeanRichard P, Bachmann D, et al. Dual targeting of BCL-XL and MCL-1 exposes a rapid and exploitable apoptotic vulnerability in non-small cell lung cancer. Cell Death Differ. 2026.

47. Eichhorn JM, Sakurikar N, Alford SE, Chu R, Chambers TC. Critical role of anti-apoptotic Bcl-2 protein phosphorylation in mitotic death. Cell Death Dis. 2013;4(10):e834.

48. Harley ME, Allan LA, Sanderson HS, Clarke PR. Phosphorylation of Mcl-1 by CDK1-cyclin B1 initiates its Cdc20-dependent destruction during mitotic arrest. EMBO J. 2010;29(14):2407–20.

49. Upreti M, Galitovskaya EN, Chu R, Tackett AJ, Terrano DT, Granell S, et al. Identification of the major phosphorylation site in Bcl-xL induced by microtubule inhibitors and analysis of its functional significance. J Biol Chem. 2008;283(51):35517–25.

50. Wang H, Zhou L, Huang F. Kinesin genes KIF4A, KIF20A and KIF11 as prognostic biomarkers in lung adenocarcinoma by integrative bioinformatic analysis and experimental validation. Sci Rep. 2025;15(1):44957.

51. LoRusso PM, Goncalves PH, Casetta L, Carter JA, Litwiler K, Roseberry D, et al. First-in-human phase 1 study of filanesib (ARRY-520), a kinesin spindle protein inhibitor, in patients with advanced solid tumors. Invest New Drugs. 2015;33(2):440–9.

52. Pan D, Kaufman JL, Htut M, Agrawal M, Mazumder A, Cornell RF, et al. Filanesib plus bortezomib and dexamethasone in relapsed/refractory t(11;14) and 1q21 gain multiple myeloma. Cancer Med. 2022;11(2):358–70.

53. Baudoin NC, Nicholson JM, Soto K, Martin O, Chen J, Cimini D. Asymmetric clustering of centrosomes defines the early evolution of tetraploid cells. Elife. 2020;9.

54. Bielski CM, Zehir A, Penson AV, Donoghue MTA, Chatila W, Armenia J, et al. Genome doubling shapes the evolution and prognosis of advanced cancers. Nat Genet. 2018;50(8):1189–95.

55. Tsuji K, Kikuchi E, Takashima Y, Shoji T, Takahashi H, Ito S, et al. Inhibition of non-homologous end joining mitigates paclitaxel resistance resulting from mitotic slippage in non-small cell lung cancer. Cell Cycle. 2023;22(17):1854–64.

56. Zhu Y, Zhou Y, Shi J. Post-slippage multinucleation renders cytotoxic variation in anti-mitotic drugs that target the microtubules or mitotic spindle. Cell Cycle. 2014;13(11):1756–64.

57. Jiang M, Zhuang H, Xia R, Gan L, Wu Y, Ma J, et al. KIF11 is required for proliferation and self-renewal of docetaxel resistant triple negative breast cancer cells. Oncotarget. 2017;8(54):92106–18.

58. Marcus AI, Peters U, Thomas SL, Garrett S, Zelnak A, Kapoor TM, et al. Mitotic kinesin inhibitors induce mitotic arrest and cell death in Taxol-resistant and -sensitive cancer cells. J Biol Chem. 2005;280(12):11569–77.

59. Tunquist BJ, Woessner RD, Walker DH. Mcl-1 stability determines mitotic cell fate of human multiple myeloma tumor cells treated with the kinesin spindle protein inhibitor ARRY-520. Mol Cancer Ther. 2010;9(7):2046–56.

60. Suleimenov M, Bekbayev S, Ten M, Suleimenova N, Tlegenova M, Nurmagambetova A, et al. Bcl-xL activity influences outcome of the mitotic arrest. Front Pharmacol. 2022;13:933112.

61. Yuda J, Will C, Phillips DC, Abraham L, Alvey C, Avigdor A, et al. Selective MCL-1 inhibitor ABBV-467 is efficacious in tumor models but is associated with cardiac troponin increases in patients. Commun Med (Lond). 2023;3(1):154.

62. Brinkmann K, McArthur K, Malelang S, Gibson L, Tee A, Elahee Doomun SN, et al. Relative importance of the anti-apoptotic versus apoptosis-unrelated functions of MCL-1 in vivo. Science. 2025;389(6764):1003–11.

63. Tao ZF, Hasvold L, Wang L, Wang X, Petros AM, Park CH, et al. Discovery of a Potent and Selective BCL-XL Inhibitor with in Vivo Activity. ACS Med Chem Lett. 2014;5(10):1088–93.

64. Wang L, Doherty GA, Judd AS, Tao ZF, Hansen TM, Frey RR, et al. Discovery of A-1331852, a First-in-Class, Potent, and Orally-Bioavailable BCL-X(L) Inhibitor. ACS Med Chem Lett. 2020;11(10):1829–36.

65. Qin X, Presser A, Johnson L, Matoba Y, Shay BS, Xu W, et al. Paclitaxel-induced mitotic arrest results in a convergence of apoptotic dependencies that can be safely exploited by BCL-X(L) degradation to overcome cancer chemoresistance. bioRxiv. 2025.

