## Supplemental Information for "Exploiting apoptotic vulnerabilities in lung cancer cells during KIF11 inhibition"

##### Supplementary Figures

Figures S1-S7

##### Supplementary Methods

Whole-genome CRISPR/Cas9 screening

##### Supplementary References

Supplementary References 1-2

### Supplementary Figures

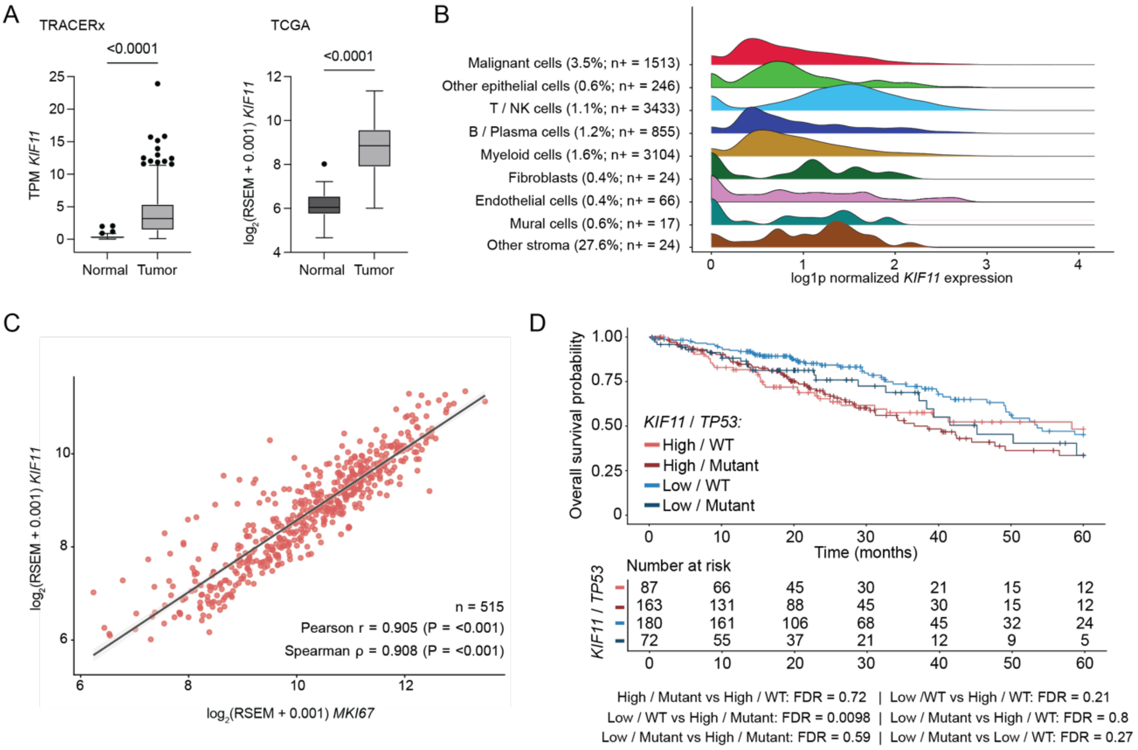


**Supplementary Figure S1: *KIF11* is upregulated in human lung adenocarcinoma cells alongside the cell proliferation marker *MKI67*.**

**A**. *KIF11* mRNA levels in healthy human lung tissue and human LUAD tumor samples from the TRACERx (normal: n=94, tumor: n=342; left panel) and TCGA (normal: n=59, tumor: n=515; right panel) cohorts. Data were analyzed by using the Mann-Whitney rank sum test. **B.** *KIF11* expression by annotated cell type. Only *KIF11* expressing cells are shown. Labels show prevalence among all cells. Each ridge scaled to equal peak height; groups with <5 cells used for density are flat. n+ = expressing cells. **C.** Correlation between *KIF11* and *MKI67* expression in the TCGA LUAD cohort (n=515). Correlations were assessed using Spearman and Pearson tests, scatterplots included ordinary least-squares regression lines with 95% confidence bands. **D.** Kaplan-Meier curves comparing overall survival between TCGA patients with *KIF11* high, *KIF11* low, *TP53* mutated, and *TP53* WT tumors, stratified by median expression levels. Data were analyzed by using log-rank tests with Benjamini–Hochberg correction across the six indicated comparisons.

A

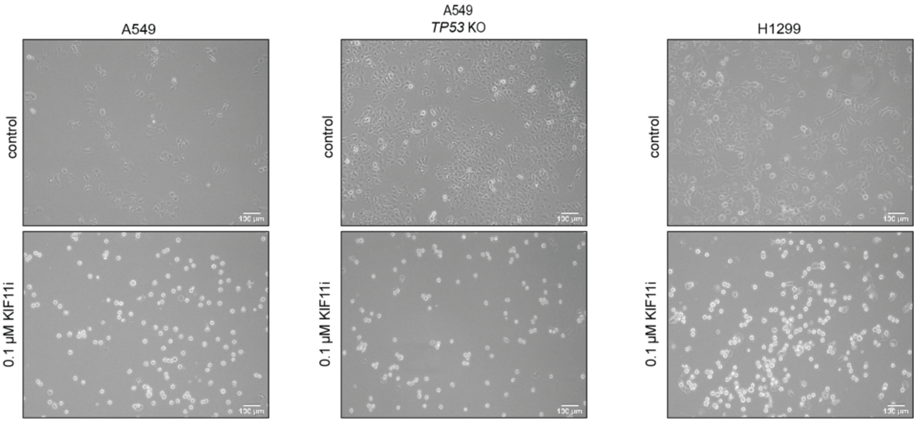


B

| Cell line | NSCLC subtype | Mutations/deletions |
| --- | --- | --- |
| A549 | LUAD | *KRAS, STK11, KEAP1, IRF4, FUS* |
| H441 | LUAD | *KRAS, TP53, RAF1, SETBP1, HIF1A* |
| HCC827 | LUAD | *EGFR, TP53 V218del (non-hotspot)* |
| H596 | LUAS | *TP53, PIK3CA, RB1, MET* |
| H358 | LUAD | *KRAS, TP53, ELF4, PIK3CG, RPTOR, MAP3K14, GLI1, NUP98* |
| H1299 | LCLC | *NRAS, TP53* |
| H23 | LUAD | *KRAS, TP53, STK11, MGAM, ZBTB20* |
| H460 | LCLC | *KRAS, PIK3CA, STK11, EPHA7, ZNF217* |

C

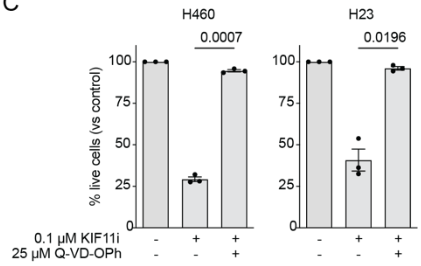


D

| Sample | Histology | Mutations status | postop. Staging | Treatment |
| --- | --- | --- | --- | --- |
| PT#1 | Acinary LUAD | *TP53* | pT2a pN0 R0 L1 V1 | Treatment-naive |
| PT#2 | LUAD | *MET, KEAP1* | ypT1a pN0 R0 L0 V0 | St.p. Chemo-immuno |
| PT#3 | LUAD | *CTNNB1, STK11* | ypT2b ypN1 (1/18) R0 L0 V0 | St.p. Chemo-immuno |
| PT#4 | Cribriform LUAD | not available | ypT3 ypN1 R0 L1 | Treatment-naive |

E

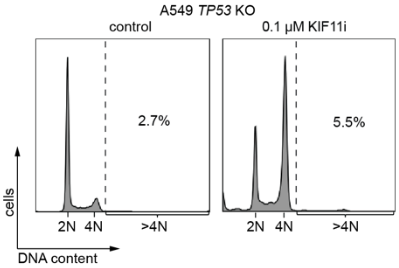


**Supplementary Figure S2: KIF11 inhibition induces mitotic arrest, apoptosis, and DNA content changes in NSCLC Models.**

**A.** Morphological assessment of the indicated KIF11i treated human lung cancer cell lines showing characteristic features of mitotic arrest, such as cellular rounding and detachment. Representative images. **B.** Histological and mutational profile of the human NSCLC cell lines used in this study. Data were retrieved from DepMap (https://depmap.org/portal/). **C.** Cell viability of KIF11i-sensitive H460 and H23 cells after 72 h treatment with 0.1 µM KIF11i in presence of the broad-spectrum caspase inhibitor Q-VD-OPh to inhibit apoptosis. Data are presented as means ± SEM of three independent experiments. Data were analyzed by using one-way ANOVA corrected with Tukey’s correction for multiple comparisons. **D.** Clinical and pathological characteristics of patients from whom primary lung cancer organoids were derived and used for this study. **E.** DNA content analysis of A549 *TP53* KO cells after 72 h of treatment with 0.1 µM KIF11i. Representative images of three independent experiments.

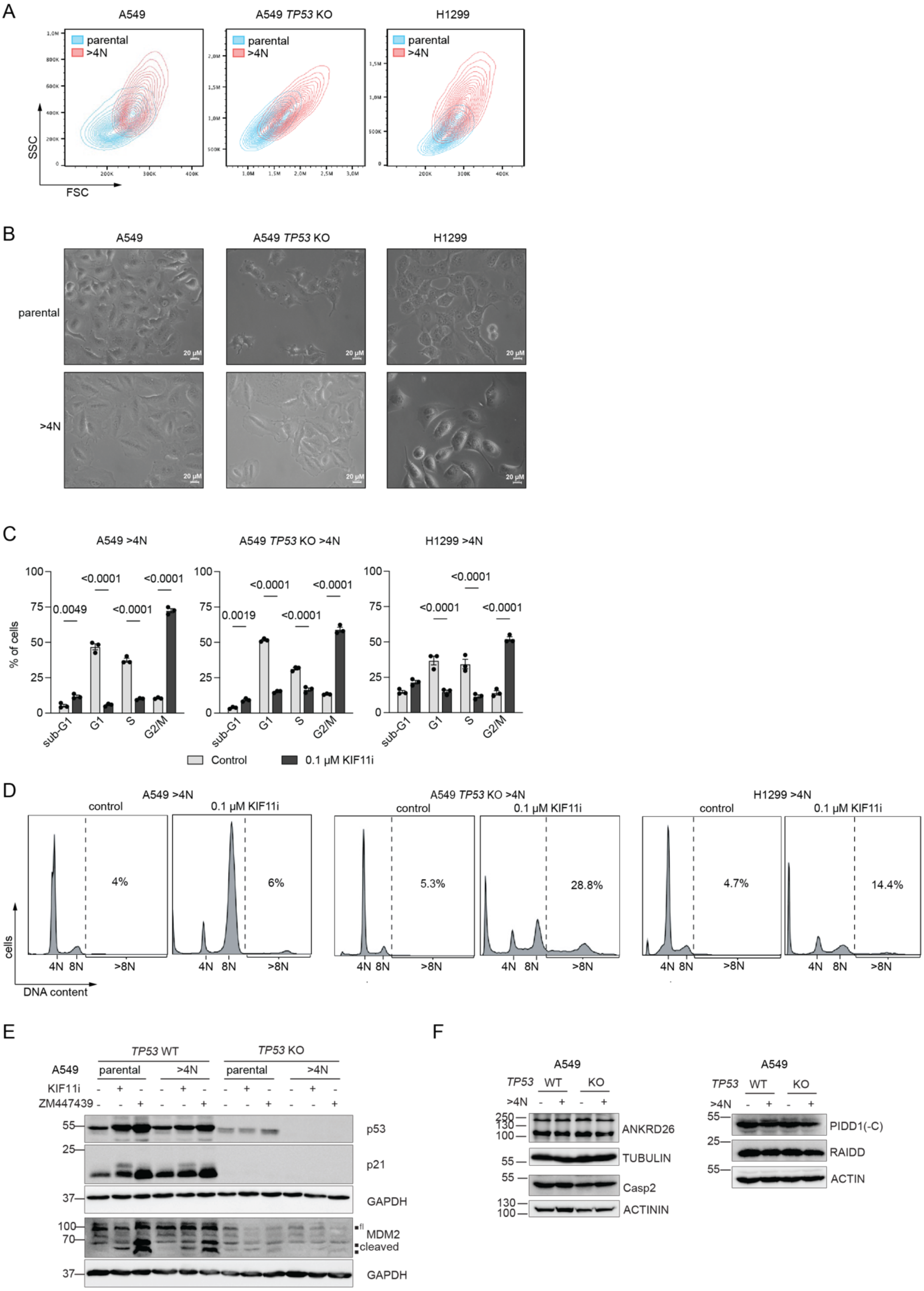


**Supplementary Figure S3: Characterization of sorted >4N polyploid human NSCLC cells that emerged after KIF11 inhibition.**

**A.** Flow cytometric assessment of indicated parental and sorted polyploid >4N human lung cancer cell lines based on forward scatter (FSC) and side scatter (SSC). **B.** Morphological assessment of sorted polyploid >4N cell lines depicting their enlarged cytoplasm and a nucleus compared to the corresponding parental cell lines. **C.** Cell cycle analysis of polyploid cell lines after 24 h treatment with 0.1 µM KIF11i. Data are presented as means ± SEM of three independent experiments and were analyzed by using two-way ANOVA corrected with Bonferoni’s correction test for multiple comparisons. **D.** DNA content analysis of the indicated >4N polyploid cell lines 72 h after treatment with 0.1 µM KIF11i. Representative images of three independent experiments. **E.** Analysis of parental A549, parental A549 *TP53* KO, A549 >4N, and A549 *TP53* KO >4N cells for changes in p53 dependent PIDDosome signaling upon 24 h treatment with 0.1 µM KIF11i or 2 µM Aurora kinase inhibitor ZM447439 assessed by immunoblotting for p53, p21 and MDM2 with probing for GAPDH used as a protein loading control. **F.** Immunoblotting for key PIDDosome components PIDD1(-C), RAIDD and Caspase2, and centriolar distal appendages protein ANKRD26, in A549 wild-type, A549 *TP53* KO, A549 >4N, and A549 *TP53* KO >4N cells. Probing for Actin and Actinin was used as a protein loading control. Blots shown in (E) and (F) are representative of three independent experiments.

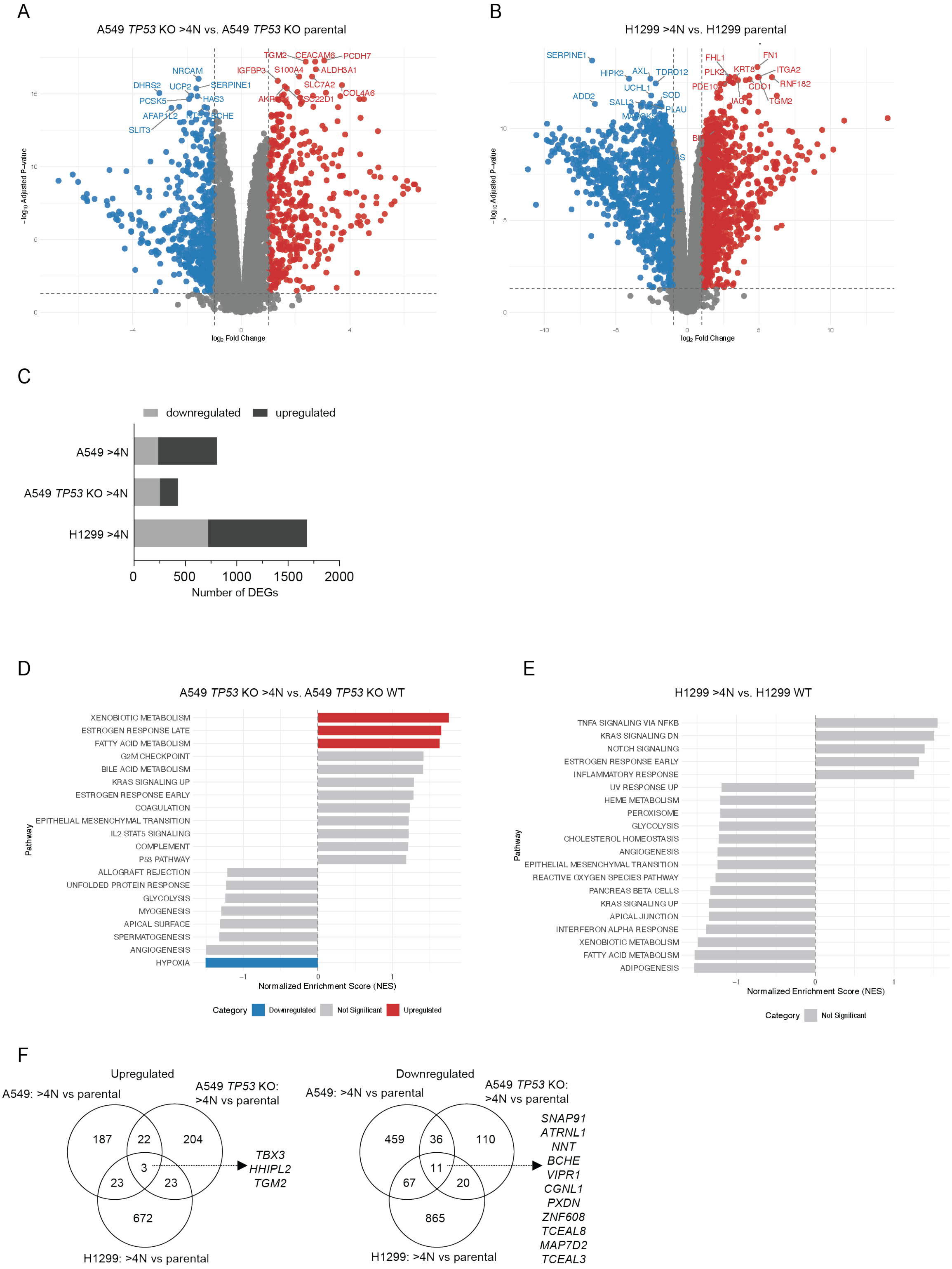



**Supplementary Figure S4: Transcriptional reprogramming in >4N polyploid NSCLC cells.**

**A** and **B.** Differential gene expression A549 *TP53* KO >4N (A) and H1299 >4N (B) cell lines compared to their corresponding parental cell lines. Significantly differentially expressed genes are highlighted. **C.** Bar graph depicting the number of differentially expressed genes in individual >4N polyploid cell lines compared to their corresponding parental cell lines. **D** and **E**. Gene Set Enrichment Analysis of A549 *TP53* KO >4N (D) and H1299 >4N (E) cell lines compared to their corresponding parental cell lines using the Hallmark gene sets. Normalized enrichment scores (NES) are shown. **F.** Venn diagrams showing the overlap of differentially expressed genes across >4N polyploid cell lines compared to their parental cell lines.

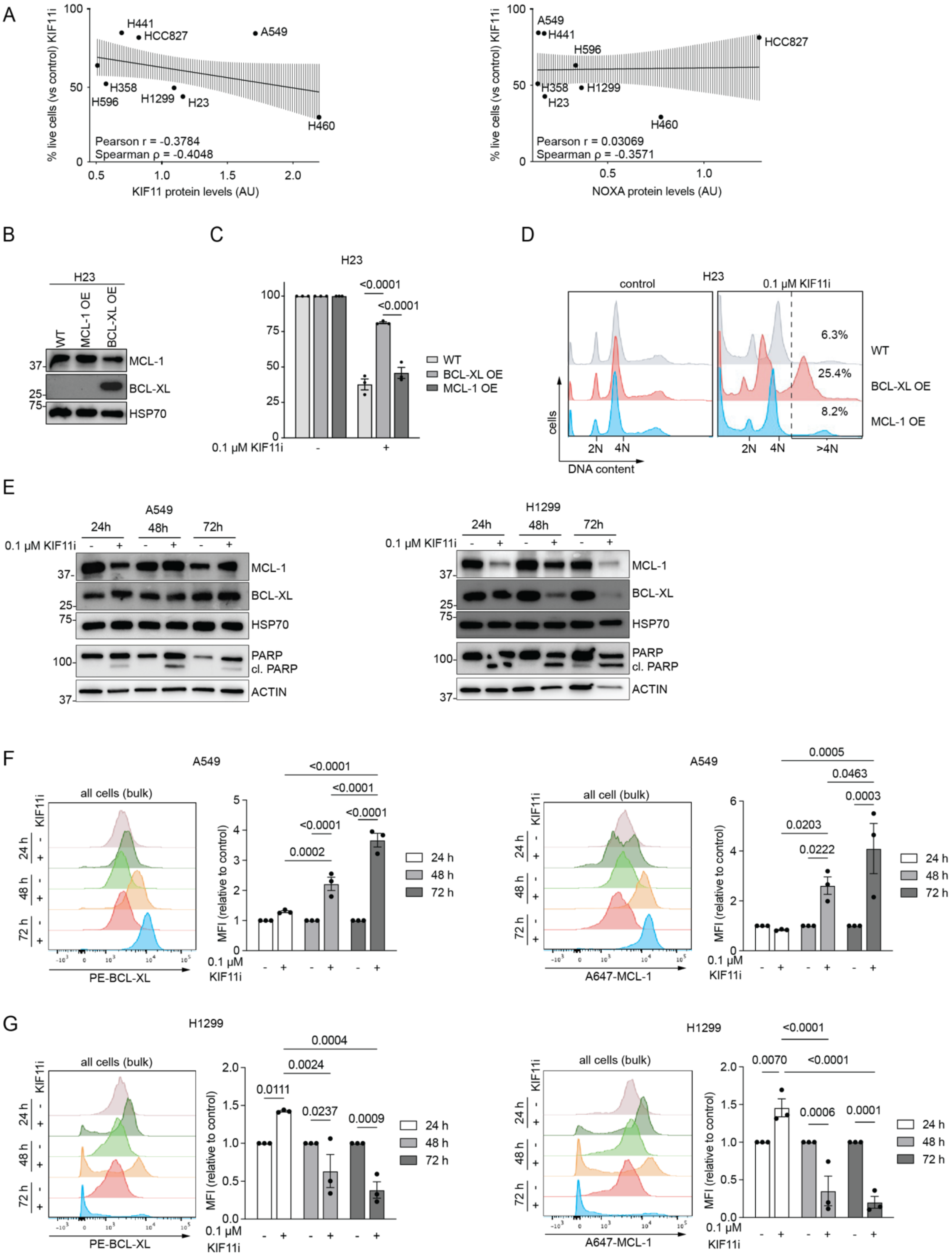


**Supplementary Figure S5: Dynamic regulation of BCL-XL and MCL-1 expression in NSCLC cells after KIF11 inhibition.**

**A.** Correlation between KIF11 and NOXA expression with KIF11 inhibitor induced cell death (72 h, 0.1 µM; see Figure 2B) across the indicated human NSCLC cell lines with horizontal bands indicating 95% confidence. Correlations were assessed using Spearman and Pearson tests. **B.** Expression of BCL-

XL and MCL-1 in parental H23 cells, and H23 cells ectopically overexpressing BCL-XL or MCL-1. Probing for Actin was used as a protein loading control. Immunoblots are representative of three independent experiments. **C.** Viability of parental H23 cells and H23 cells overexpressing BCL-XL or MCL-1 following 72 h treatment with 0.1 µM KIF11i. **D.** DNA content analysis of parental, BCL-XL and MCL-1 overexpressing H23 cell lines after 72 h of treatment with 0.1 µM KIF11i. Representative flow cytometry histograms of three independent experiments are shown. **E.** BCL-XL and MCL-1 expression analysis in A549 and H1299 cells treated with 0.1 µM KIF11i for 24, 48 or 72 h. Immunoblots were probed with antibodies against MCL-1, BCL-XL, PARP (cleaved PARP is a marker of apoptosis), HSP70 and Actin, the latter two used as protein loading controls. Immunoblots shown are representative of three independent experiments. **F** and **G.** Intracellular flow cytometric analysis of BCL-XL and MCL-1 proteins in bulk cells (surviving and dying): A549 cells (F) and H1299 cells (G) after 24, 48 and 72 h treatment with 0.1 µM KIF11i. Data in (C), (F), and (G) are presented as mean ± SEM of three independent experiments and were analyzed by two-way ANOVA corrected with Tukey’s correction test for multiple comparisons. p values are indicated in the graphs.

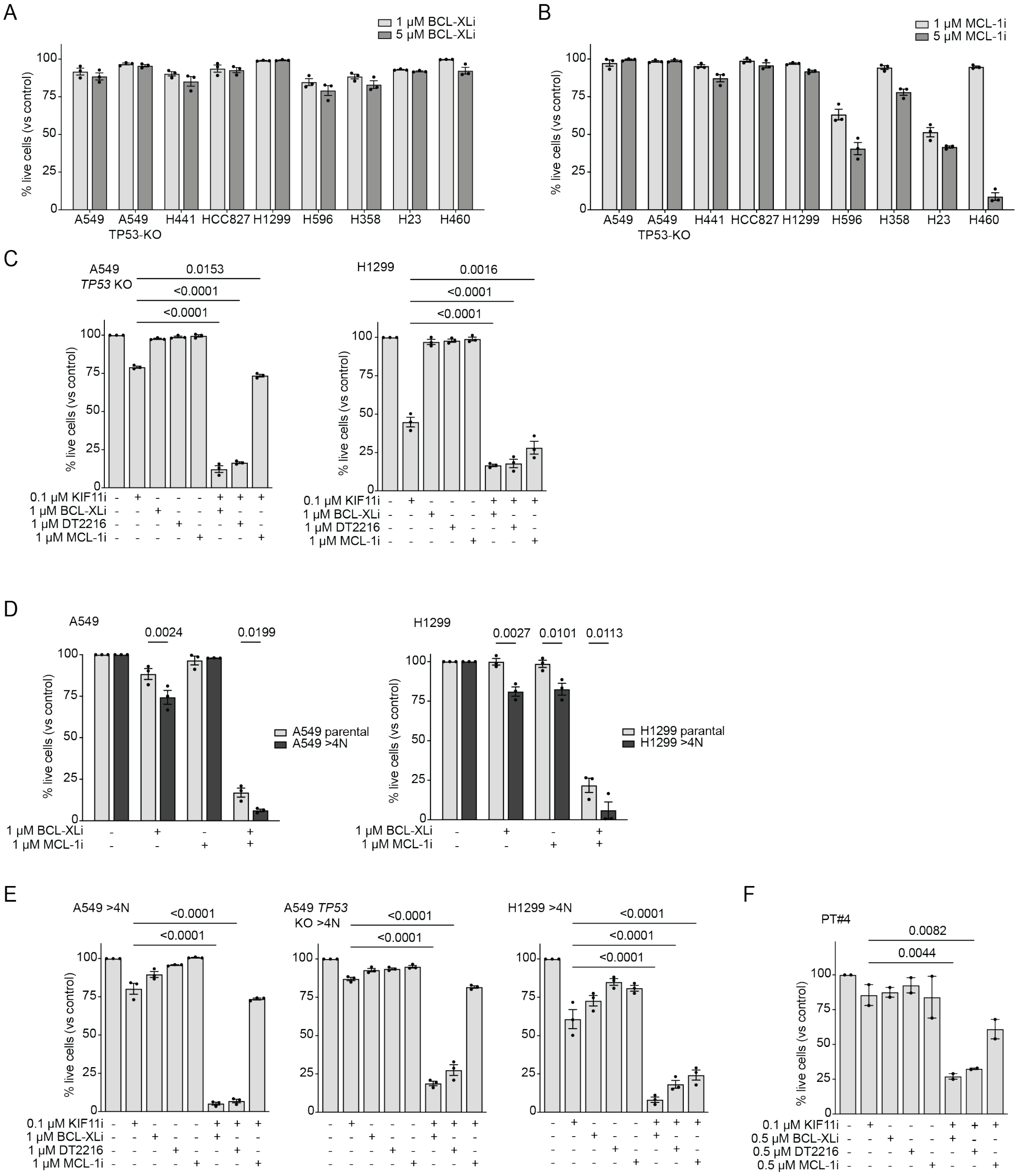



**Supplementary Figure S6: Inhibition of BCL-XL or MCL-1 enhances KIF11 inhibitor induced killing of human NSCLC cells including polyploid >4N cells and patient derived LUAD organoids.** **A** and **B.** Viability of the indicated NSCLC cell lines after 72 h of treatment with 1 or 5 µM BCL-XLi (A-1331852) (A) or 1 or 5 µM MCL-1i (S63845) (B). **C.** Viability analysis of the indicated human NSCLC cell lines after 72 h of treatment with 0.1 µM KIF11i, 1 µM BCL-XLi (A-1331852), 1 µM BCL-XL PROTAC degrader (DT2216), and 1 µM MCL-1i (S63845), or the indicated combinations of agents. **D.** Viability of the indicated 2N parental and >4N polyploid cell lines after 72 h of treatment with 1 µM BCL-XLi, 1 µM MCL-1i, or their combination, demonstrating the retention of typical

NSCLC dependencies on both of these pro-survival BCL-2 family proteins. **E.** Viability of the indicated >4N polyploid lung cancer cell lines after 72 h of treatment with 0.1 µM KIF11i, 1 µM BCL-XLi, 1 µM DT2216, or 1 µM MCL-1i, or the indicated combinations of these agents. **F.** Cell viability analysis of patient-derived LUAD organoid PT#4 measured by using the CellTiter-Glo® 3D Cell Viability Assay after 72 h of treatment with 0.1 µM KIF11i, 0.5 µM BCL-XLi, 0.5 µM DT2216 or 0.5 µM MCL-1i alone or with the indicated combinations of these agents. Data in (A) to (E) are presented as mean ± SEM of three independent experiments. Data presented in (F) are presented as mean ± SEM of two independent experiments, due to limited material. Data in (C), (E) and (F) were analyzed by using one-way ANOVA corrected with Tukey’s correction test for multiple comparisons. Data in (D) were analyzed by using two-way ANOVA corrected with Bonferoni’s correction test for multiple comparisons. p values are indicated in the graphs.

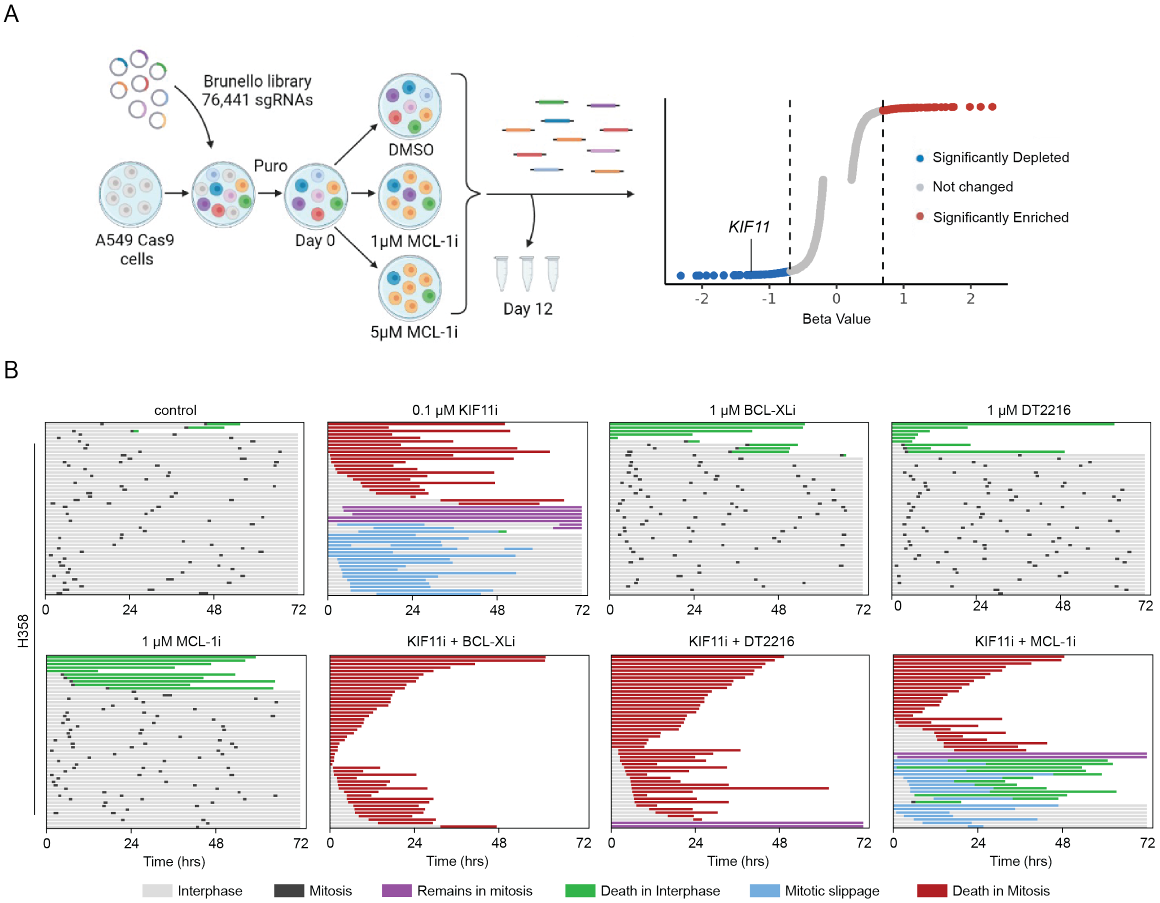


**Supplementary Figure S7: KIF11 targeting cooperates with inhibition of pro-survival BCL-XL or MCL-1 in killing A549 human lung cancer cells.**

**A.** Schematic illustration of performed genome-wide CRISPR screen. MCL-1i-resistant A549 cells expressing Cas9 were transduced with the lentivirus carrying CRISPR gene knockout library (Brunello) at MOI<0.4 and cells were then selected with puromycin. Cells were treated with DMSO as a control, or with 1 µM or 5 µM MCL-1i (S63845) for 12 days. NGS sequencing revealed *KIF11*-targeting sgRNAs as one of the most depleted in MCL-1i treated samples, indicating the existence of synthetic lethality with MCL-1 inhibition. **B.** Cell fate profiles of H358 cells following 72 h of treatment with 0.1 µM KIF11i, 1 µM BCL-XLi (A-1331852), 1 µM BCL-XL PROTAC degrader (DT2216), 1 µM MCL-1i (S63845) or with the indicated combinations of these agents. Cells were imaged every 10 min, and 50 cells/condition were randomly tracked and cell fate assessed according to cell morphology.

### Supplementary Methods

#### Whole-genome CRISPR/Cas9 screening

Human CRISPR Knockout Pooled (Brunello) Library (1) was used to perform a whole-genome CRISPR screen. Cas9-expressing A549 cells were transduced with lentivirus carrying the library with low infection efficiency (multiplicity of infection ($MOI<0.4$)) to get a mixed population of cells where individual cells have individual mutations (one cell – one sgRNA). A representation of 500 cells per sgRNA was kept throughout the experiment. Transduced cells were selected by puromycin treatment (7 days). Selected cells were then treated for 12 days with either DMSO (negative control), 1 µM or 5 µM MCL-1 inhibitor (S63845) to deplete cells harboring sgRNAs targeting genes whose loss sensitizes against MCL-1 inhibition. After the selection process, genomic DNA was isolated using QIAamp DNA Blood Maxi Kit (Qiagen, cat. #51192) according to the manufacturer's protocol. Changes in sgRNA expression was determined by performing indexing PCRs and next-generation sequencing. MAGeCK pipeline (2) was used to evaluate significant changes in sgRNAs representation.

### Supplementary References


1. Doench JG, Fusi N, Sullender M, Hegde M, Vaimberg EW, Donovan KF, et al. Optimized sgRNA design to maximize activity and minimize off-target effects of CRISPR-Cas9. Nat Biotechnol. 2016;34(2):184-91.
2. Li W, Xu H, Xiao T, Cong L, Love MI, Zhang F, et al. MAGeCK enables robust identification of essential genes from genome-scale CRISPR/Cas9 knockout screens. Genome Biol. 2014;15(12):554.
